# Linkage-aware diploid genome inference using pangenome graphs

**DOI:** 10.64898/2026.11.30.770268

**Authors:** William T. Doan, Ghanshyam Chandra

**Affiliations:** Department of Computer Science, The University of Texas at Dallas, TX 75080, USA; Intel Corporation

**Keywords:** pangenome graphs, genome inference, phasing

## Abstract

A pangenome graph represents haplotype-resolved assemblies of many individuals as a sequence graph. Each assembled haplotype, called a reference haplotype, is a walk in the graph. Genome inference uses the graph and a new sample’s reads to infer its haplotypes. For a diploid genome, we model the two haplotypes as mosaics of the reference haplotypes. Read depth constrains genotypes but does not determine long-range phase. Read-pair and panel linkage provide phase information. In pipelines that fix genotypes before read-based phasing, linkage introduced during phasing cannot revise the genotypes. A reference haplotype may revisit a vertex, so inference must track positions along reference haplotypes.

**Results:** We introduce Frequency-aware Diploid Path Inference (FDPI) for jointly inferring two mosaic haplotypes in a directed pangenome graph. FDPI combines a coverage score based on observed read *k*-mer counts with a linkage score based on read pairs and the reference panel, subject to a recombination constraint. We prove FDPI NP-hard and develop a joint dynamic programming algorithm that uses beam search for chromosome-scale inference. An upper bound on the optimum provides an instance-specific *a posteriori* approximation certificate for each returned pair.

We implement FDPI in `DipGenie` v2 and compare it with the `VG + HapCUT2` and `PanGenie + HapCUT2` genotyping and phasing pipelines on HG002 chromosome 1 using the Human Pangenome Reference Consortium (HPRC) release 2 panel. We evaluate Illumina paired-end reads with and without Hi-C, using six coverage levels for each read type (2× to 58.7× for short reads and to 56.2× for Hi-C). With short reads and Hi-C, `DipGenie` v2 achieves the lowest switch and Hamming error rates up to 32×. It orients phase blocks along the chromosome from 8×, with 11.2% Hamming error. Both pipelines first reach a Hamming error rate below 11.2% at 32×. With all retained reads, `VG + HapCUT2` has the lowest switch and Hamming error rates. `DipGenie` v2 also achieves the highest F1 score for structural variants (SVs) at every depth and for single-nucleotide polymorphisms (SNPs) up to 8× among the tested methods. With short reads alone, it retains its advantages in switch error, SV calling and low-depth SNP calling, but none of the tested methods consistently orients phase blocks across the chromosome without Hi-C. The results on HG002 chromosome 1 demonstrate the potential of joint genotyping and phasing in directed pangenome graphs, particularly at low sequencing depth.

**Availability and Implementation:** https://github.com/gsc74/DipGenie.

## 1 Introduction

Long-read sequencing now yields haplotype-resolved assemblies of individual human genomes. The Human Pangenome Reference Consortium (HPRC) has combined such assemblies into pangenome references. Its first release contains 47 samples, and release 2 contains 230 samples [41, 44]. CHM13 is one of the references [46]. The pangenome graphs are built by aligning the assemblies to one another [21, 27, 38]. In a pangenome graph, each vertex is labelled with a DNA sequence. Sequence shared by several haplotypes is represented by the same vertices. Variants form alternative paths between them, and each haplotype is a walk through the graph [18, 50]. The assembled haplotypes are called *reference haplotypes* and together form the *panel. Genome inference* uses the graph and a new sample’s reads to reconstruct its haplotypes, represented as two walks for a diploid sample [15, 50].

Diploid genome inference comprises genotyping and phasing. The genotype of a variant site specifies which alleles the sample carries and on how many of its two haplotypes. The phase specifies which alleles at distinct heterozygous sites lie on the same haplotype [5, 62]. Read depth constrains genotypes but does not determine long-range phase. Phase can be inferred from reads or read pairs spanning heterozygous sites or statistically from reference-panel linkage [5, 16, 51]. Illumina paired-end reads usually link only nearby alleles within one DNA fragment. Short reads therefore phase variants within *phase blocks*: sets of heterozygous variants phased relative to each other. A Hi-C read pair can link alleles across a whole chromosome and thereby orient the phase blocks [16, 58].

A common approach separates genotyping from read-based phasing. Some genotypers estimate the genotypes of known variants from read alignments to variant graphs, as in `Paragraph` and `GraphTyper2` [8, 17]. Others use probabilistic models of read *k*-mers (substrings of length *k*), as in `BayesTyper`, `KAGE` and `PanGenie` [15, 23, 60]. Statistical methods phase genotypes against reference panels [4, 13]. Methods for low-coverage imputation and haplotype inference from long reads jointly infer genotypes and phase [14, 56, 57]. Read-based methods such as `WhatsHap` and `HapCUT2` phase called genotypes using aligned reads [16, 51]. Other approaches combine read and population evidence [3]. In pipelines that fix genotypes before read-based phasing, linkage used during phasing cannot revise the genotypes. Long reads also enable de novo haplotype-resolved assembly without a reference panel. Examples include `Verkko` and `Shasta` with `GFAse` [42, 54]. `hifiasm` and `Verkko2` can also phase with Hi-C [2, 9].

Genome inference can instead reconstruct the two haplotypes as walks in the pangenome graph, deriving genotypes and phase from the same two walks. `Locityper` selects the most likely pair of locus haplotypes at targeted loci [52]. Several methods infer each haplotype as a mosaic of reference haplotypes, following the Li and Stephens model [39]. The inferred walk follows one reference haplotype and occasionally switches to another. Each switch counts as a recombination. VG samples local haplotypes according to read *k*-mer counts [61]. Other methods pose genome inference as an optimization problem over walks: `PHI` finds one mosaic that maximizes matches to read *k*-mers with few recombinations. Its authors prove the haploid inference problem NP-hard and solve it by integer programming [7]. `DipGenie` v1 infers two mosaics under a bound on their total number of recombinations. It assigns each *k*-mer a homozygous or heterozygous class before inference [6]. DiGi uses integer quadratic programming to infer two mosaic haplotypes from read *k*-mer evidence without explicitly modeling read-pair linkage [45]. Andrukhovskyi et al. select two walks through read-supported vertices by dynamic programming and minimum-cost flow [1]. In the diploid formulations of `DipGenie` v1, `DiGi` and Andrukhovskyi et al., phase follows from the selected reference haplotypes or inferred walks. `DipGenie` v1 rewards placing each heterozygous *k*-mer on exactly one haplotype. The sample’s read-pair linkage does not enter the three diploid optimization problems. Shen et al. use Hi-C to infer a haploid genome as a source-to-sink path in a directed acyclic genome graph. Their objective optimizes the confidence of inferring topologically associating domains. They also construct Hi-C contact matrices on the inferred path [59].

A formulation that infers the two haplotypes and their phase jointly from read coverage and linkage faces three algorithmic difficulties. First, the contribution of a *k*-mer confined to one region depends only on the haplotype choices within the region. A Hi-C read pair whose ends cover two distant variants couples the choices at both ends. The objective therefore does not decompose into independent regions. Second, exchanging the remaining parts of the two haplotypes at a vertex that both traverse can change their phase. Under the conditions of Section 2.2, it preserves the coverage score. In FDPI, we apply the recombination bound to the pair before suffix exchanges. Third, representing multiple copies of a repeated sequence by the same vertices can create cycles. A reference haplotype can then traverse the same vertex more than once. The vertex alone cannot determine whether an inferred haplotype advances to the next position on the selected reference haplotype or recombines. Inference must therefore track positions along reference haplotypes.

To address the algorithmic difficulties, we make the following contributions:

1. **Formulation and algorithm**. We introduce FDPI (Problem 1), which jointly infers two mosaic paths from read *k*-mer counts and linkage from read pairs and the reference panel, under a recombination constraint. Here, *frequency-aware* refers to the observed read counts. We prove FDPI NP-hard even on acyclic graphs without linkage (Theorem 1). We develop a joint dynamic programming algorithm with beam search for chromosome-scale inference in directed pangenome graphs (Section 2.3) and provide an instance-specific *a posteriori* approximation certificate for each returned pair (Theorem 2).
2. **Evaluation**. We evaluate `DipGenie` v2 on HG002 chromosome 1 using the HPRC release 2 panel on CHM13 v2.0, with HG002 excluded from the panel [44, 46]. We compare it with `VG + HapCUT2` and `PanGenie + HapCUT2` using Illumina paired-end reads with and without Hi-C at six sequencing depths for each read type. We assess variant calling against the Genome in a Bottle (GIAB) v5.0q benchmark and phasing against the HG002 Q100 assembly (Section 3) [25, 47].
3. **Results**. With Hi-C, `DipGenie` v2 has the lowest switch and Hamming error rates up to 32×. At 8×, its Hamming error rate is 11.2%, against 37.5–45.3% for the pipelines. `VG + HapCUT2` has the lowest switch and Hamming error rates with all retained reads. With and without Hi-C, `DipGenie` v2 has the highest structural variant (SV) F1 at every depth and single-nucleotide polymorphism (SNP) F1 up to 8×. Without Hi-C, it retains the lowest switch error rate at every depth, but none of the methods consistently orients phase blocks across the chromosome. Across the HG002 chromosome 1 experiments, every returned pair has a certified approximation ratio of at most 1.038. On 64 cores, `DipGenie` v2 requires at most 3.6 hours and 131 GiB of memory; `VG + HapCUT2` and `PanGenie + HapCUT2` take at most 45 and 43 minutes, respectively, and each uses at most 137 GiB of memory.

## 2 Methods

### 2.1 Preliminaries

#### Notation

Let *Σ* be a finite alphabet. Unless stated otherwise, we use the DNA alphabet *Σ* = {A, C, G, T}, with A complementary to T and C complementary to G. Let *Σ*^*\**^ be the set of all finite strings over *Σ*, including the empty string *ε*, and *Σ*^+^ = *Σ*^*\**^*\*{*ε*} the set of nonempty strings. A string *x* = *x*[1] *· · · x*[|*x*|] *∈ Σ*^+^ has length |*x*| . Its reverse complement rc(*x*) is *x*[|*x*|] *· · · x*[1] with each letter replaced by its complement. Let ℕ = {0, 1, 2, …} and [*n*] = {1, …, *n*} for any integer *n ≥* 1, with [*n*] = *∅* for *n <* 1. Let ℚ and ℝ denote the rational and real numbers, respectively. A subscript *≥*0 restricts a number set to its nonnegative elements, and a subscript *>* 0 restricts it to its positive elements. The Iverson bracket [*A*] *∈* {0, 1} equals 1 if statement *A* is true and 0 otherwise. Sequences are indexed from 1.

#### Pangenome graph, panel and occurrences

We first represent the reference haplotypes and the transitions that an inferred haplotype may follow. A pangenome graph *G* = (*V, E, σ, ℋ*) consists of a finite directed graph (*V, E*), vertex labels *σ* : *V → Σ*^+^ and a *panel ℋ* = (*H*_1_, …, *H*_*m*_) of *m ≥* 1 reference haplotypes. Vertex labels may consist of a single letter. Here *E ⊆ V × V* . Each reference haplotype is a walk *H*_*j*_ = (*H*_*j*_[1], …, *H*_*j*_[|*H*_*j*_|]) in (*V, E*), and the reference-haplotype walks together cover *V* and *E*.

A reference haplotype can visit a vertex several times, for example once in each copy of a repeat. We therefore represent inferred haplotypes as walks over panel positions, called *occurrences*. Their set is 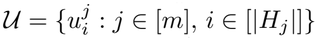, where 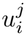 is position *i* of *H*_*j*_. The map *π* : *𝒰 → V* sends each occurrence to its vertex in *G*: 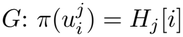. *Continuation edges E*_*H*_ join consecutive positions of a reference haplotype, and *recombination edges E*_*R*_ join other occurrences whose vertices are adjacent in *G*:

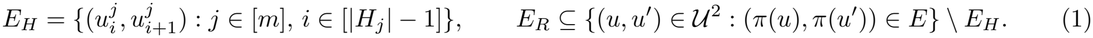

For the segment dynamic program and its certificate, *E*_*R*_ contains every transition between occurrences that follows a directed edge of *G*, except the continuation edges in *E*_*H*_ . Thus a continuation advances to the next position on the same reference haplotype. Any allowed transition that does not do so is a recombination, even if it reaches another position on the same reference haplotype.

##### Mosaic paths

A walk *P* = (*P* [1], …, *P* [|*P*|]) in (*U, E*_*H*_ *∪ E*_*R*_) spells *σ*(*P*) = *σ*(*π*(*P* [1])) *· · · σ*(*π*(*P* [|*P*|])) *∈ Σ*^+^. Its number of recombinations is *r*(*P*) = |{*i ∈* [|*P*| *−* 1] : (*P* [*i*], *P* [*i* + 1]) *∈ E*_*R*_}|*∈* ℕ. We require an inferred haplotype to start at the first position of a reference haplotype and end at the last position of a reference haplotype. Accordingly, *P* is a *mosaic path* if 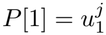 and 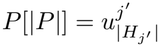 for some *j, j*^*′*^ *∈* [*m*]. It consists of at most *r*(*P*) + 1 subpaths of reference haplotypes. We also use *H*_*j*_ for its occurrence path 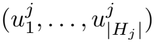. The occurrence representation follows the expanded-graph construction (Appendix A, Figure A1) [6, 7].

#### Diploid pairs and targets

A *diploid pair P* = (*P*_1_, *P*_2_) consists of two mosaic paths. Reads are compared with *P* through a finite indexed family *S* of *targets*, such as *k*-mers or minimizers. We must distinguish a target’s occurrence count within one haplotype from its presence on zero, one or both haplotypes. Each *s ∈ S* has a string *σ*_*s*_ *∈ Σ*^+^ and an occurrence threshold *θ*_*s*_ *∈* ℕ, *θ*_*s*_ *≥* 1. Targets may share a string. For *S ∈ Σ*^+^, occ_*s*_(*S*) *∈* ℕ is the number of positions *i ∈* [|*S*| *−* |*σ*_*s*_| + 1] at which *S* spells *σ*_*s*_ or rc(*σ*_*s*_). We define *χ*(*s, S*) = [occ_*s*_(*S*) *≥ θ*_*s*_]; the threshold applies to occurrences within a haplotype sequence. With the *presence indicator χ*_*j*_(*s*) = *χ*(*s, σ*(*P*_*j*_)) of *s* on path *j ∈ {*1, 2*}*,

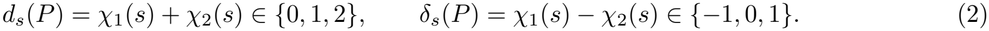

We omit the argument *P* in *d*_*s*_(*P*) and *δ*_*s*_(*P*) when the pair is fixed. Thus *d*_*s*_ is the number of inferred haplotypes on which *s* is present. A target *s* is *homozygous, heterozygous* or *absent* if *d*_*s*_ = 2, 1 or 0, respectively. When *d*_*s*_ = 1, its *orientation δ*_*s*_ indicates the path that carries it.

#### Evidence

We now assign weights to the evidence used to compare candidate diploid pairs. Observed read counts provide evidence for a target’s presence on zero, one or both inferred haplotypes. Each target has coverage weights *h*_*s*_, *t*_*s*_, *a*_*s*_ *∈* ℚ_*≥*0_ for *d*_*s*_ = 2, 1, 0, respectively. The coverage weights satisfy *h*_*s*_ + *t*_*s*_ + *a*_*s*_ *≤* 1. The weights are fixed within each optimization stage; Section 2.4 describes their derivation.

Read pairs supply additional evidence by linking targets observed at their two ends. A *linked observation f*, such as a read pair, has observed target sets *S*_*f*1_, *S*_*f*2_ *⊆ S*. Its eligible pairs form a set *A*_*f*_ *⊆ {{s, s*^*′*^*}* : *s ∈ S*_*f*1_, *s*^*′*^ *∈ S*_*f*2_, *s ≠ s*^*′*^*}*. Observations with *A*_*f*_ = *∅* are discarded. For each retained observation, we assign normalized weights *α*_*f*_ : *A*_*f*_ *→* ℚ_*≥*0_, with 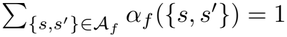. The observation has confidence *κ*_*f*_ *∈* ℚ *∩* [0, 1]. The confidence equals 1 in stage 1 and the observation’s class confidence in stage 2 (Section 2.4). In stage 2, we also discard observations with 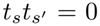 for all {*s, s*^*′*^} *∈ A* _*f*_ . A linked observation does not specify the sequence between its targets. The panel adds signed relations between targets that tend to occur on the same or on different reference haplotypes. The sign of each relation is the sign of the targets’ linkage disequilibrium (Appendix D.1) [35].

### 2.2 Problem formulation

We seek two mosaic paths that jointly explain target presence and linkage. The objective therefore has a coverage term for individual targets and a linkage term for target pairs. We define the coverage and linkage terms first, then specify the recombination constraint and the resulting problem.

#### Coverage score

The coverage score depends on the number of inferred haplotypes on which each target is present. Each target contributes exactly one of its three weights, according to its value of *d*_*s*_:

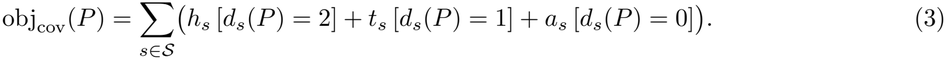

With *θ*_*s*_ = 1 for every target, weights (1, 0, 0) for targets classified as homozygous and (0, 1, 0) for targets classified as heterozygous recover the coverage objective of Chandra et al. [6]. The earlier formulation fixes target classes before inference and gives no reward for absence.

#### Linkage score

Two diploid pairs can have equal coverage scores yet place linked targets on different paths. To distinguish them, we score whether target pairs occur on the same or on different inferred haplotypes, as supported by the reads or panel. For each observation *f* and *{s, s*^*′*^*} ∈ A*_*f*_, we create a *phase factor g* with endpoints 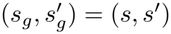, relation *τ*_*g*_ = 1 and weight 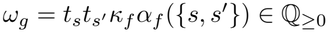. Since 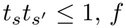 contributes at most *κ*_*f*_ . Each panel relation is a phase factor *g* with endpoints 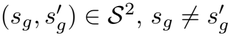, relation *τ*_*g*_ *∈ {−*1, 1*}* and weight *ω*_*g*_ *∈* ℚ_*≥*0_ (Appendix D.1). The read and panel factors together form a finite indexed multiset *ℰ* ; factors with equal endpoints stay distinct. A factor with *τ*_*g*_ = 1 tests whether some path carries both endpoints. A factor with *τ*_*g*_ = *−* 1 tests whether distinct paths carry the two endpoints. We define the *linked-presence factor ϕ*_*g*_(*P*) by

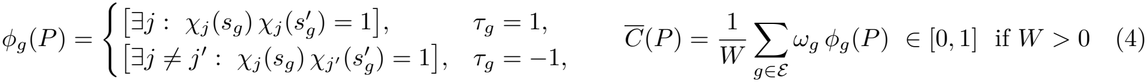

with *j, j*^*′*^ *∈ {*1, 2*}* and *W* = ∑_*g∈ℰ*_ *ω*_*g*_ *∈* ℚ_*≥*0_. Thus 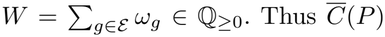 is the fraction of the total phase-factor weight satisfied by the inferred pair *P* . If *W* = 0, we set 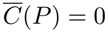. We write *ϕ*_*g*_ for *ϕ*_*g*_(*P*) when the pair is fixed. All factors refer to the same two paths, however far apart their targets are. Phase is therefore scored globally. A global swap of the two paths leaves the score unchanged. Disconnected linkage evidence can create additional ties.

For two present targets, making either target homozygous satisfies the linked-presence factor even if the heterozygous orientation violates it. Making a target absent on both paths sets all its linked-presence factors to zero and removes any reward they contributed (Appendix D.2, Table A2). For fixed 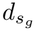 and 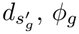, *ϕ*_*g*_ is constant unless both targets are heterozygous. For two heterozygous targets, 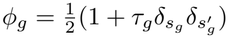. Hence, with all values *d*_*s*_ fixed, maximizing 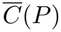 is equivalent to maximizing 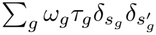 over the heterozygous orientations. The resulting objective is a signed graph-phasing objective, as in haplotype-aware assembly [9]. HapCUT2 uses related graph-cut methods to optimize a fragment likelihood [16]. Here the orientations must be realized by the two inferred walks.

#### Suffix exchanges

Before imposing the recombination bound, we distinguish recombinations along the inferred paths from an exchange of their suffixes. A suffix exchange at a common vertex can change phase while preserving the coverage score; we give sufficient conditions below. We allow suffix exchanges without counting them toward the recombination bound (Figure 1). The bound therefore applies to an *unexchanged pair*, from which the output pair is obtained by exchanges at *admissible exchange vertices V*_*X*_ *⊆ V* .

**Fig. 1:**
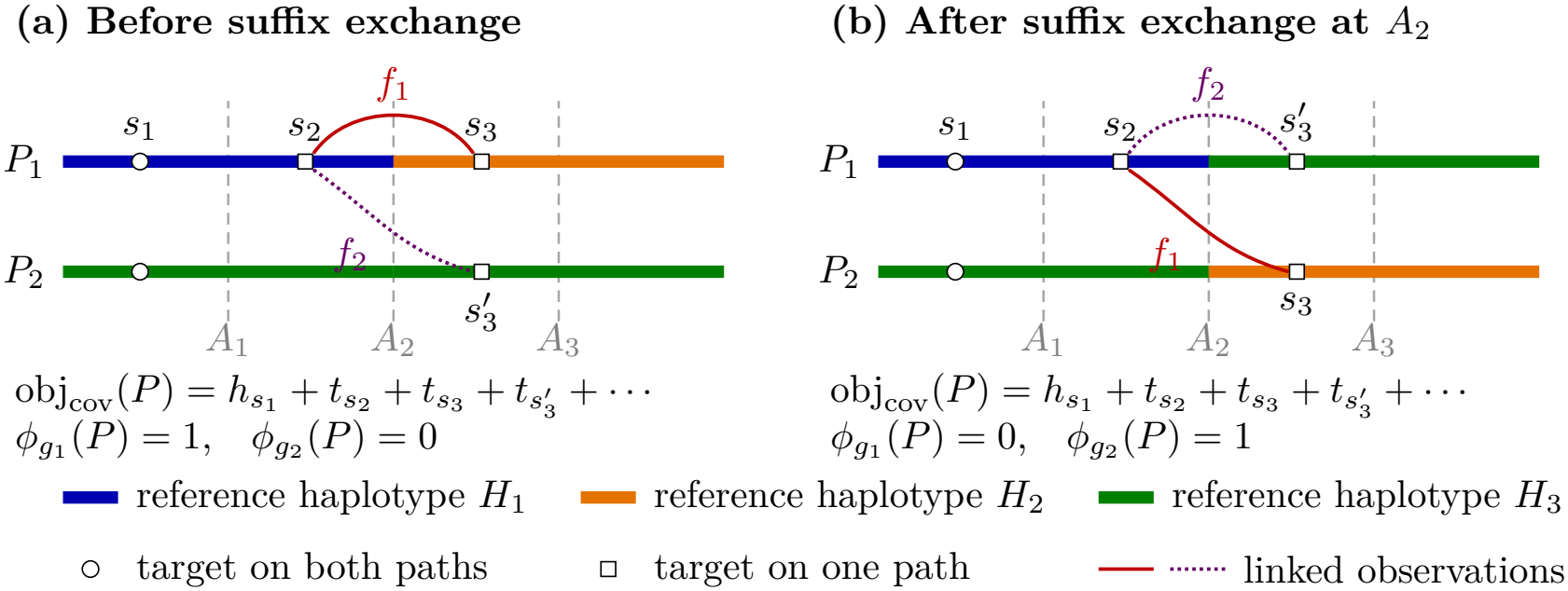
Suffix exchanges between inferred haplotype paths. In each panel, *P* = (*P*_1_, *P*_2_) denotes the displayed pair. All illustrated targets have occurrence threshold 1. (a) *P*_1_ follows *H*_1_ and switches to *H*_2_ at shared vertex *A*_2_ (dashed), using one recombination; *P*_2_ follows *H*_3_. Target *s*_1_ lies on both paths and scores 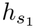; targets *s*_2_, *s*_3_ and 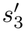 lie on one path each and score 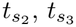 and 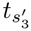. Observations *f*_1_ and *f*_2_ give factors *g*_1_ and *g*_2_ with 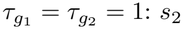: *s*_2_ and *s*_3_ share a path 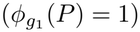, whereas *s*_2_ and 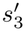 do not 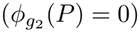. (b) The suffixes of *P*_1_ and *P*_2_ from panel (a) are exchanged after *A*_2_. After the exchange, *P*_1_ switches from *H*_1_ to *H*_3_ and *P*_2_ from *H*_3_ to *H*_2_ at *A*_2_. In panel (b), FDPI assigns zero additional recombination cost to the suffix exchange at shared vertex *A*_2_ because it reassigns the existing suffixes between the two paths while preserving the coverage score (Lemma 1). The bound applies to the original pair in panel (a), so the pair in panel (b) satisfies a recombination bound of one (Equation (5)). The exchange swaps 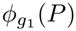 and 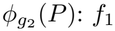: *f*_1_ favors (a), whereas *f*_2_ favors (b).

For a diploid pair *P*, a set of *exchange points* is a set 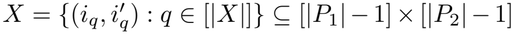 with 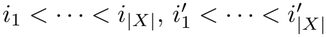 and 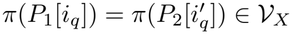. Each path has at least one letter before and after every exchange point. We set 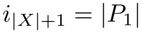 and 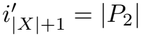. The exchange points in *X* divide *P*_1_ into subpaths *P*_1,1_ = (*P*_1_[1], …, *P*_1_[*i*_1_]) and *P*_1,*q*_ = (*P*_1_[*i*_*q*−1_ + 1], …, *P*_1_[*i*_*q*_]) for 1 < *q* ≤ |*X*| + 1. We define *P*_2,*q*_ analogously using *P*_2_ and *i*^*′*^. The *exchange* ex_*X*_ (*P*) = (*P*_1,1_*P*_2,2_*P*_1,3_ *· · ·, P*_2,1_*P*_1,2_*P*_2,3_ *· · ·*) alternates them. Its paths keep valid endpoints. We require each transition created by an exchange to belong to *E*_*H*_ *∪ E*_*R*_, so both output paths are mosaics. For a recombination bound *R ∈* ℕ, the feasible set

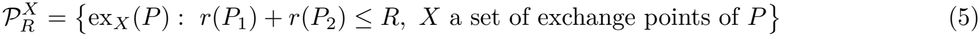

constrains the unexchanged pair before exchanges, so ex_*X*_ (*P*) may use more than *R* recombinations. With *X* = *∅*, every pair with *r*(*P*_1_) + *r*(*P*_2_) *≤ R* is feasible.

##### Problem 1

*(Frequency-aware diploid path inference, FDPI)*. Given the following as input:

- A directed pangenome graph *G* = (*V, E, σ, ℋ*) and a set *E*_*R*_ of allowed recombination edges.
- A target family *S*, with a string *σ*_*s*_, occurrence threshold *θ*_*s*_ and coverage weights (*h*_*s*_, *t*_*s*_, *a*_*s*_) for each target *s*.
- Phase factors *ℰ*, each with target endpoints (*s*_*g*_, 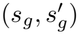), relation *τ*_*g*_ and weight *ω*_*g*_.
- A set *V*_*X*_ of admissible exchange vertices.
- A recombination bound *R ∈* ℕ and a linkage-score weight *λ ∈* ℚ_*≥*0_.

We seek two mosaic paths *P*_1_ and *P*_2_ whose diploid pair *P* = (*P*_1_, *P*_2_) maximizes

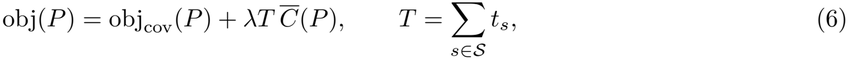

subject to 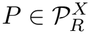 . The output must therefore be obtainable by admissible suffix exchanges from a pair with at most *R* recombinations in total (Equation (5)).

The first term scores target presence, and the second scores the arrangement of linked targets on the two paths. The parameter *λ* controls the relative weight of coverage and linkage; it is not a likelihood ratio. With *λ* = 1, *T* scales the normalized linkage score by the sum of *t*_*s*_ over all targets. Figure 1 illustrates how an exchange can change the linkage score while preserving coverage.

The feasible set 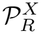 is finite and contains (*H*_1_, *H*_1_) (Appendix A), so 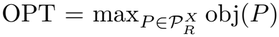 exists. The decision version asks whether some 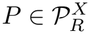 has obj(*P*) *≥ ϑ* for a threshold *ϑ ∈* ℚ. It is NP-hard even for coverage-only acyclic instances, which motivates a restricted search. Full proofs are given below and in Appendix B (Table A1).

##### Theorem 1

**(NP-hardness)**

*The decision version of Problem 1 is NP-hard even over the binary alphabet Σ* = *{*0, 1*}, when G is acyclic, V*_*X*_ = *ℰ* = *∅, θ*_*s*_ = 1 *and* (*h*_*s*_, *t*_*s*_, *a*_*s*_) = (1, 0, 0).

*Proof sketch*. We reduce from the NP-complete Directed Hamiltonian Path problem. For an input graph *G*_*H*_ = ([*n*], *F*), we construct a pangenome DAG *G* with a source, a sink and *n* layers. Layer *j ∈* [*n*] contains a vertex *v*_*i,j*_ for every *i ∈* [*n*], and edges between consecutive layers follow *F* . Following Chandra et al. [7], we label *v*_*i,j*_ with a padded binary string *c*_*i*_, so that every occurrence of *c*_*i*_ in a concatenation of labels is a complete label and no reverse complement occurs. The panel contains a two-vertex walk per edge and a one-vertex walk per vertex, the targets are the strings *c*_*i*_, *R* = 2(*n* + 1) and *ϑ* = *n*. A mosaic path contains every target if and only if it visits one vertex per layer with distinct first indices, that is, follows a Hamiltonian path of *G*_*H*_ . We can construct such a mosaic path using *n* recombinations. A pair reaches *ϑ* if and only if both of its paths contain every target, so the instance has a solution if and only if *G*_*H*_ has a Hamiltonian path (Appendix B.1, Figure A2). *□*

Exchanging suffixes could create or destroy target occurrences that span the exchange point, or split the occurrences of a repeated target between the paths. The next lemma gives sufficient conditions for exchanges to preserve the coverage score. Let *k* = max_*s∈S*_ |*σ*_*s*_| *∈* ℕ (*k* = 1 if *S* = *∅*). An occurrence *ends in* a subpath that spells its last letter.

##### Lemma 1

**(Exchanges preserve coverage)**. *Let P* = (*P*_1_, *P*_2_) *be a diploid pair and X a set of its exchange points. Assume that, at every exchange point, the two path prefixes have at least k−* 1 *letters and their last k−* 1 *letters agree. Assume also that, for each target s with h*_*s*_ ≠ *t*_*s*_ *or θ*_*s*_ *>* 1, *there is an index q ∈* [|*X*| + 1] *such that every occurrence of σ*_*s*_ *or its reverse complement on either path ends in P*_1,*q*_ *or P*_2,*q*_. *Then exchanging suffixes at the points in X preserves the coverage score*, obj_cov_(ex_*X*_ (*P*)) = obj_cov_(*P*).

*Proof sketch*. We apply exchanges from last to first, leaving the prefixes at each remaining exchange point unchanged. An occurrence has at most *k* letters, so it starts at most *k −* 1 letters before the subpath in which it ends. The *k −* 1 letters before every exchange point agree on both paths, so each occurrence remains associated with the subpath in which it ends. The exchange therefore maps the occurrences of every target bijectively. The term of a target with *h*_*s*_ = *t*_*s*_ and *θ*_*s*_ = 1 depends only on whether the target occurs on some path, which is preserved. Any other target has all occurrences ending in subpaths *P*_1,*q*_ and *P*_2,*q*_ of one index *q*. The subpaths *P*_1,*q*_ and *P*_2,*q*_ remain intact, so the target’s occurrence counts on the two paths are kept or swapped and *d*_*s*_ is unchanged (Appendix B.2). *□*

### 2.3 Segment domain and dynamic programming

We solve FDPI with a joint dynamic program that constructs both mosaic paths together. A direct search over (*U, E*_*H*_ *∪ E*_*R*_) would match targets using a string-matching automaton. The search would also track each target’s occurrence count on each path, capped at its threshold. Even before allowing suffix exchanges, there are Π_*s*_(*θ*_*s*_ + 1)^2^ possible tuples of occurrence counts (4^|*S*|^ when all *θ*_*s*_ = 1; Appendix C.1). To reduce the number of dynamic programming states, we restrict the positions at which an inferred path can switch between reference haplotypes.

#### Shared vertices and segments

We use *shared vertices* that occur exactly once on every reference haplotype, in the same order. Recall that *k* is the maximum target-string length, with *k* = 1 if *S* = *∅*. For *k >* 1, we select only shared vertices whose labels contain at least *k −* 1 letters. Other vertices may have shorter labels. At each selected shared vertex, we define a *cut* as the position after the first *k −* 1 letters of its label, or after the first letter if *k* = 1. We use only cuts that leave at least one letter on each side in the sequence spelled by every reference haplotype. A one-letter shared vertex can therefore be used for a cut when *k* = 1 or *k* = 2, provided every reference haplotype continues after it. The *k −* 1 letters before each cut agree across the panel.

When a cut lies inside a vertex label, we virtually subdivide the vertex into two consecutive vertices labeled by the corresponding prefix and suffix. If the cut follows the last letter of the label, no subdivision is needed. We call the resulting graph and panel the *normalized instance*. The notation *G, U, E*_*H*_ and *E*_*R*_ henceforth refers to the normalized instance, and *V*_*X*_ consists of the shared vertices immediately preceding the cuts. The feasible set 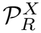, its optimum OPT, and all feasibility and certificate statements use the normalized instance. Subdivision preserves spelled strings but can introduce additional admissible exchange points.

The *B −* 1 cuts divide each reference haplotype into *B ≥* 1 consecutive subpaths, called *segments*, numbered 1, …, *B*. The entire subpath between two consecutive cuts forms one segment, even when it contains several vertices. Cut *b* separates segments *b* and *b* + 1, for *b* = 1, …, *B −* 1. For each segment *b* ∈ [*B*], let *z*_*b*_ = (*z*_*b*1_, *z*_*b*2_) ∈ [*m*]^2^ be an ordered pair of reference-haplotype indices. Its component *z*_*bj*_ is the index selected for inferred path *P*_*j*_, for *j ∈* {1, 2} . In the *segment domain, P*_*j*_ follows segment *b* of 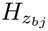. Both paths may follow the same reference haplotype in a segment, so *z*_*b*1_ = *z*_*b*2_ is allowed. With no cuts, *B* = 1 and each inferred path is a complete reference haplotype. An occurrence ending exactly at a cut belongs to the preceding segment. The dynamic program extends both paths by one segment at a time. Similarly, VG haplotype sampling selects haplotypes independently in blocks of the graph [61].

To ensure that suffix exchanges at the selected cuts preserve the coverage score, we also impose the target condition of the exchange lemma. A target is *confined* to segment *b* if all its occurrences on all reference haplotypes end in segment *b*. Only confined targets may have *h*_*s*_ ≠ *t*_*s*_ or *θ*_*s*_ *>* 1. The evidence weights satisfy the restriction on *h*_*s*_ and *t*_*s*_ (Section 2.4, Appendix D.1).

#### Recombination cost between segments

At each cut, the two reference haplotypes chosen for the next segment can be matched to the preceding pair directly or after exchanging the paths. Since suffix exchanges do not count toward the bound, we choose the matching with the fewest recombinations. Let 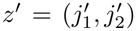 and *z* = (*j*_1_, *j*_2_) be the preceding and new index pairs in [*m*]^2^. Under the assumption on *E*_*R*_ in Section 2.1, we define the recombination-cost function *c* : [*m*]^2^ × [*m*]^2^ *→ {*0, 1, 2*}* by

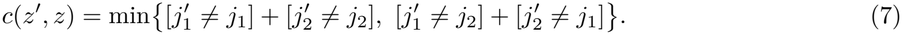

#### Frontier

A target may occur in several segments, and a phase factor may relate targets in different segments. We therefore retain each target’s presence indicators until every coverage term or phase factor that depends on them has been scored.

For segment *b ∈* [*B*] and index pair *z* = (*j*_1_, *j*_2_) *∈* [*m*]^2^, we count the occurrences of each target *s ∈ S* ending in segment *b* of 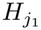and 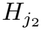. For *b >* 1, we include occurrences beginning in the *k −* 1 letters before the segment. Comparing each count with *θ*_*s*_ gives two presence indicators. Let *S*_*b,z*_ *⊆ S* contain the targets with at least one indicator equal to 1, and let *χ*_*b*_(*z*) : *S*_*b,z*_ *→ {*0, 1*}*^2^ record their indicator pairs, in the order of inferred paths *P*_1_, *P*_2_. A target outside *S*_*b,z*_ has pair (0, 0).

A *scored factor g* is a coverage term or a phase factor with its objective coefficient. A phase factor has coefficient *λTω*_*g*_*/W*, or 0 if *W* = 0. To evaluate each factor only after its value is determined, we assign it to the last segment in which any of its targets can have a presence indicator of 1 under some choice of *z*. Let ℱ_*b*_ contain the factors assigned to segment *b*. Each factor is therefore scored exactly once. If all presence indicators for a factor’s targets are 0 in every segment under every index pair, the factor is constant and is added at initialization.

The information retained between segments is the *frontier*, a map *η* : *S*_*η*_ *→* {0, 1} ^2^. After segment *b*, all states use the same domain *S*_*η*_ *⊆ S*. A target belongs to the domain if a factor scored after *b* needs it and some index pair gives it a presence indicator of 1 in at least one of segments 1, …, *b*. The *j*th component of *η*(*s*) is the Boolean OR of the presence indicators for *s* on *P*_*j*_ over segments 1, …, *b*, for *j ∈* {1, 2} (Figure 2).

**Fig. 2:**
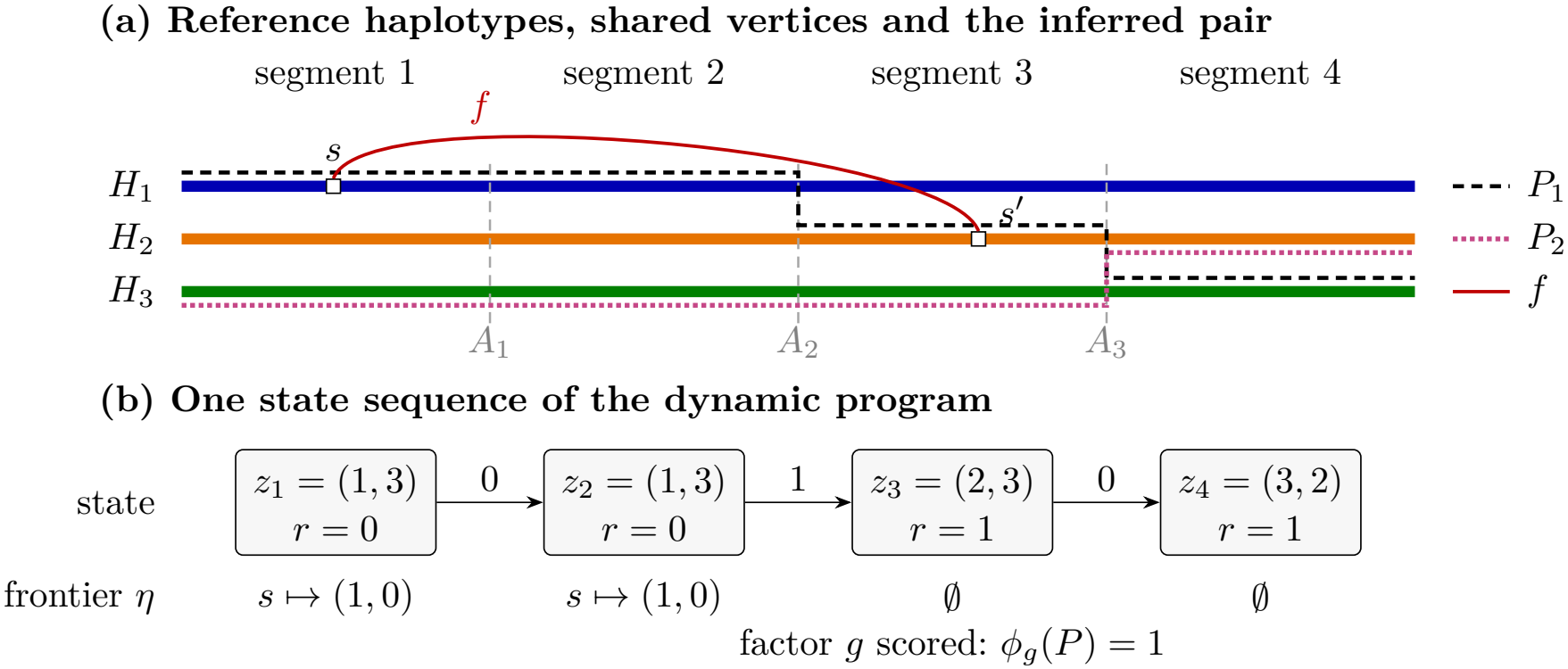
Segment dynamic program for the pair *P* = (*P*_1_, *P*_2_). The components of *z*_*b*_ identify the reference haplotypes followed by *P*_1_ and *P*_2_ in segment *b*, respectively. Both targets have occurrence threshold 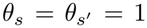. (a) Three cuts, after shared vertices *A*_1_, *A*_2_, *A*_3_, divide each reference haplotype into four segments. In segments 1–4, *P*_1_ follows *H*_1_, *H*_1_, *H*_2_, *H*_3_ and *P*_2_ follows *H*_3_, *H*_3_, *H*_3_, *H*_2_. Target *s* lies on *H*_1_ in segment 1 and *s*^*′*^ on *H*_2_ in segment 3, with no other occurrences; a linked observation *f* gives them a factor *g* with *τ*_*g*_ = 1. Red curves show linkage, not edges. Arrows show dynamic-programming transitions, labeled by their costs *c*(*z*_*b −* 1_, *z*_*b*_). (b) The transition (1, 3) *→* (2, 3) at *A*_2_ increases cumulative recombination cost *r* from 0 to 1. In panel (b), FDPI assigns zero additional recombination cost to the suffix exchange at shared vertex *A*_3_ because it reassigns the *H*_2_ and *H*_3_ suffixes between *P*_1_ and *P*_2_ while preserving the coverage score. Thus (2, 3) *→* (3, 2) leaves *r* = 1 (Equation (7)). The frontier *η* retains *s ↦* (1, 0), meaning presence on *P*_1_ and absence from *P*_2_, until *g* is scored in segment 3, when both targets lie on *P*_1_ (*ϕ*_*g*_(*P*) = 1).

Entries equal to (0, 0) may be omitted from storage; an omitted target has value (0, 0). Retaining presences until their last use follows variable-elimination principles [12]. Before the first segment, the frontier is the empty map, denoted by *∅*. We write |*η*| = |*S*_*η*_| for the number of targets in its domain, including targets with indicator pair (0, 0). The operation *∨*is pointwise OR on the union of domains, with value (0, 0) for a target missing from one domain. Taking the OR preserves the definition of *χ*_*j*_(*s*). For *θ*_*s*_ = 1, a target is present on *P*_*j*_ if at least one segment gives *P*_*j*_ a presence indicator of 1. For *θ*_*s*_ *>* 1, all occurrences of the target are counted within one segment.

For *b ∈* [*B*], let *η*^*′*^ be the frontier after segment *b−* 1 (*η*^*′*^= *∅* when *b* = 1), and let *z ∈* [*m*]^2^ be the new index pair. The update has three steps. We first form 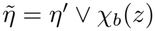. We then add 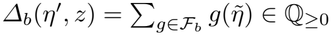, where 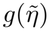 is the value of *g* on the presences 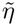. If ℱ_*b*_ = *∅, Δ*_*b*_(*η*^*′*^, *z*) = 0. Finally, we restrict the map to the common frontier domain after segment *b* and assign (0, 0) to any missing target. The resulting map is update_*b*_(*η*^*′*^, *z*).

#### State and recurrence

We can now compare partial solutions using their last reference-haplotype pair, recombination cost and frontier. A *prefix pair* consists of the first *b* segments of each inferred path, for *b ∈* [*B*]. For *r ∈* {0, …, *R*}, *z ∈* [*m*]^2^ and a frontier map *η* on the domain after segment *b*, let *D*_*b*_[*r, z, η*] be the maximum score of such a prefix pair. The pair must have first-segment indices *z*_11_ *≤ z*_12_, end in index pair *z* with frontier *η*, and have cumulative recombination cost exactly *r*. The prefix score sums the factors in *F*_1_, …, *F*_*b*_ and the values of the constant factors added at initialization. Thus *D*_*b*_[*r, z, η*] *∈* ℚ_*≥*0_ *∪ {−∞}*, with value *−∞* if no such prefix pair exists. We initialize *D*_1_[0, *z*, update_1_(*∅, z*)] to *Δ*_1_(*∅, z*) plus the constant factors, for *z* = (*j*_1_, *j*_2_) in [*m*]^2^ with *j*_1_ *≤ j*_2_. We set all other entries at *b* = 1 to *−∞*. Restricting the first index pair to *j*_1_ *≤ j*_2_ is valid because exchanging the two entire paths changes neither the score nor the cost.

For *b ∈ {*2, …, *B}*, a preceding state (*r*^*′*^, *z*^*′*^, *η*^*′*^) has *r*^*′*^*∈ {*0, …, *R}, z*^*′*^ *∈* [*m*]^2^ and frontier *η*^*′*^ after segment *b −* 1. Extending the prefix with index pair *z* gives cost *r* = *r*^*′*^ + *c*(*z*^*′*^, *z*), frontier *η* = update_*b*_(*η*^*′*^, *z*) and additional score *Δ*_*b*_(*η*^*′*^, *z*). For a new state (*r, z, η*) with *r ≤ R*, we maximize over the preceding states that give cost *r* and frontier *η*:

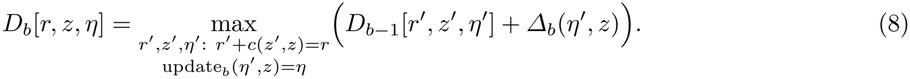

An empty maximum has value *−∞*. For *R* = 0, only transitions with *c*(*z*^*′*^, *z*) = 0 are allowed, including admissible suffix exchanges. At *b* = *B*, every factor has been scored and the frontier is empty. We trace back the state of maximum score at *B* with *r ≤ R*. When *B* = 1, the initialized states are already complete pairs. If *S* = *∅*, all scores are 0 and any feasible returned pair is optimal.

Lemma 2 establishes that the recovered pair is feasible and that the recurrence is exact on the segment domain when all states are retained.

##### Lemma 2

**(Optimality within the segment domain)**

*For the normalized instance and admissible exchange vertices of Section 2.3, the joint dynamic program in Equation (8), with all states retained, returns a feasible pair* 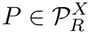 *maximizing* obj(*P*) *(Equation* (6)*) among all pairs represented by index-pair sequences z*_1_, …, *z*_*B*_ *∈* [*m*]^2^ *satisfying* 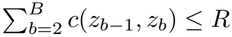. *Every sequence satisfying the bound defines a feasible pair in the segment domain, where P*_*j*_ *follows segment b of* 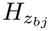 . *Suffix exchanges at the selected shared vertices satisfy the conditions of Lemma 1 and preserve the coverage score*.

*Proof sketch*. For feasibility, we choose a minimum-cost direct or swapped matching at each shared vertex using Equation (7). The matchings define an unexchanged pair with at most 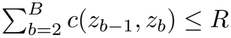 recombinations.

Exchanging its suffixes at shared-vertex prefixes in *V*_*X*_ recovers the prescribed index-pair sequence. By Equation (5), the result lies in 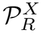. The *k −* 1 letters before each cut agree on all reference haplotypes, hence on every segment-domain path. Every target with *h*_*s*_ ≠ *t*_*s*_ or *θ*_*s*_ *>* 1 is confined to one segment, so its occurrences end in subpaths of one index. For optimality, each factor is scored exactly once, so the total score of a complete pair *P* equals obj(*P*). The frontier records every presence that unscored factors still need. Thus prefixes with equal (*r, z, η*) admit the same feasible continuations with the same additional scores (Appendix B.3). *□*

#### Beam search

Let *K ∈* ℕ_*>*0_ be the beam width, the maximum number of states retained per segment. The segment restriction reduces the search space, but the frontier can still make the number of states exponential. With |*η*| targets in the frontier *η* and two presence indicators per target, there are up to (*R* + 1)*m*^2^4^|*η*|^ states per segment; an empty frontier has one possible assignment. For chromosome-scale inference, we therefore prune states by beam search, retaining at most *K* states per segment [43]. We first merge states with equal (*r, z, η*), keeping the maximum score. We then rank states by their score plus an *admissible completion bound*: an upper bound on the additional score achievable from the remaining segments (Appendix C.2) [24, 26]. The bound computation separates the two haplotype transitions, using a max-plus analogue of the optimization in MaCH [40]. We retain the *K* highest-ranked distinct states, or all states if fewer than *K* are available. We repeat in reverse segment order unless the forward search attains its upper bound on the segment-domain optimum (Appendices C.1 and C.2). The beam search makes *O*(*BKm*^2^) extensions per direction. Section 2.5 compares the returned score with an upper bound over all of 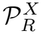. Appendix C details the search.

### 2.4 Evidence weights and two fixed optimization stages

The formulation and dynamic program take the coverage weights and phase-factor weights as given. We now describe how the reads and panel determine the coverage and phase-factor weights. Coverage weights are based on observed short-read counts. Both short reads and Hi-C supply linked observations. We recalibrate linkage confidences after inferring an initial pair. We therefore use two optimization stages, keeping the weights fixed within each stage. Stage 1 jointly infers the two mosaic haplotypes using coverage and linkage evidence. Stage 2 retains the two reference haplotypes selected in each segment and refines phase under the recalibrated weights (models in Appendix D).

#### Weights derived from read counts

At low coverage, the observed read count may support several values of *d*_*s*_. The coverage weights reflect uncertainty about target presence. Let *p*_*s*_(*d*) *∈* [0, 1] be the posterior probability that *d*_*s*_ = *d*, for *d ∈ {*0, 1, 2}, given the observed read count of the target string. We use a negative-binomial count model with zero inflation, calibrated on conserved strings [34, 53]. Repeated and copy-threshold targets instead use mixtures over panel copy counts (Appendix D.1). To convert the posterior probabilities *p*_*s*_(*d*) into coverage weights, let *d*^*\**^ be a value of *d* maximizing *p*_*s*_(*d*) and *θ*_clip_ *∈* ℝ_*>*0_ a clipping threshold. We assign weights

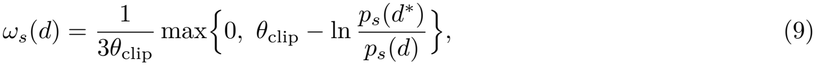

with *ω*_*s*_(*d*) = 0 if *p*_*s*_(*d*) = 0. The weights satisfy 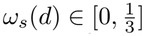. The weight is 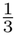 at *d*^*\**^ and decreases with the log odds against each alternative. We obtain 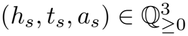 by rounding each component of (*ω*_*s*_ (2), *ω*_*s*_ (1), *ω*_*s*_ (0)). For targets whose string occurs in several segments, we instead round (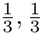, 0). The rounded weights reward presence equally on one or both inferred haplotypes. Rounding preserves *h*_*s*_ + *t*_*s*_ + *a*_*s*_ *≤* 1 (Appendix D.4).

#### Two stages

Stage 1 uses the full objective with read and panel factors to select two reference haplotypes for each segment. The selected reference-haplotype segments determine the genotypes. We then reorient the paths and refine the reference-haplotype choices using resource-constrained dynamic programming (Appendix C.3) [30]. Stage 2 keeps the two reference haplotypes chosen in each segment of the stage-1 solution 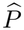. Let obj^(2)^(*P*) denote obj(*P*) in Equation (6) evaluated using the final stage-2 weights. Stage 2 refines phase by evaluating candidate pairs *P* with obj^(2)^(*P*). The weights remain fixed during the search. The stage-2 exchanges preserve feasibility and the coverage score (Lemmas 1 and 2; Appendix C.4).

#### Linkage calibration

We group linkage factors by evidence source and read-pair separation. To weight the classes, we adapt the distance-dependent Hi-C calibration of `HapCUT2` and `hifiasm` [9, 16]. Let *P* ^rd^ be the stage-1 pair 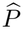 reoriented using only read factors. We estimate class confidences from *P* ^rd^ . Using *P*^rd^ avoids calibrating panel relations directly against the orientation they helped choose. Calibration measures consistency with *P* ^rd^, not true error rates. The class definitions, calibration equations and weight normalization are given in Appendix D.1.

### 2.5 A posteriori approximation guarantee

Restricting changes of reference haplotype to shared vertices and pruning DP states can exclude an optimal pair. We therefore assess the returned pair against an upper bound valid for every pair in 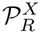, including pairs outside the segment domain. We bound the coverage and linkage contributions separately. Each target contributes at most its largest coverage weight, so we define *U*_cov_ = *∑*_*s∈S*_ max {*h*_*s*_, *t*_*s*_, *a*_*s*_ }. The normalized linkage score is at most 1 when *W >* 0 and is 0 when *W* = 0, giving *U*_ph_ = *λT* [*W >* 0]. Thus *U*_ph_ = 0 also when *λ* = 0 or *T* = 0. Their sum *U* = *U*_cov_ + *U*_ph_ bounds the full objective and can be computed without knowing an optimal solution. The bound treats target presences and phase factors independently, without enforcing graph or recombination constraints.

#### Theorem 2

**(*A posteriori* certificate)**

*For the normalized instance and admissible exchange vertices of Section 2.3, the joint dynamic program and its refinement (Section 2.4) return a feasible pair* 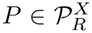 *satisfying* obj(*P*) *≤* OPT *≤ U. The values* obj(*P*), OPT *and U are evaluated with the final stage-2 weights. If* obj(*P*) *>* 0, *then* obj(*P*) *≥* OPT */ρ*(*P*), *where ρ*(*P*) = *U/* obj(*P*).

*Proof*. Stage 1 returns an index-pair sequence satisfying the recombination constraint. Stage 2 reorients segments without changing the recombination cost 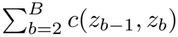 (Appendices C.3 and C.4). Lemma 2 therefore gives 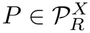, and obj(*P*) *≤* OPT. For any 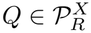, one term of Equation (3) applies per target, so obj_cov_(*Q*) *≤ U*_cov_. Also, *ϕ*_*g*_(*Q*) *≤* 1 gives 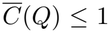. Together with 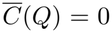 when *W* = 0, the linkage bound yields 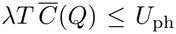. Summing the two bounds gives OPT *≤ U* . When obj(*P*) *>* 0, division by obj(*P*) gives OPT */* obj(*P*) *≤ ρ*(*P*).

For obj(*P*) *>* 0, *ρ*(*P*) is an instance-specific *a posteriori* approximation certificate. It bounds the ratio of the optimal objective value to the returned value, including the effects of the shared-vertex restriction and pruning. A value close to 1 certifies an objective value close to optimal; it does not certify genotyping or phasing accuracy. If *U* = obj(*P*) = 0, nonnegativity forces OPT = 0, and we report *ρ*(*P*) = 1. If obj(*P*) = 0 *< U*, the upper bound *U* provides no finite multiplicative certificate.

We define the component ratios *ρ*_cov_(*P*) = *U*_cov_*/* obj_cov_(*P*) and 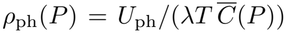when their respective denominators are positive. Each bounds the approximation ratio for its component. If both are defined, then *ρ*(*P*) *≤* max {*ρ*_cov_(*P*), *ρ*_ph_(*P*)} (Corollary 1, Appendix B.4). A zero component score leaves its component ratio undefined; the total certificate remains valid whenever obj(*P*) *>* 0. We recompute the certificate from the output haplotype sequences using the final rounded weights (Appendix B.4).

## 3 Results

### 3.1 Implementation details

We implemented our diploid inference algorithm in C++ as `DipGenie` v2. The tool accepts a pangenome reference as either a graph (GFA format) or a phased panel VCF with its reference sequence (FASTA format). Given paired-end short reads and optional Hi-C reads of a diploid sample, `DipGenie` v2 outputs the two inferred haplotype sequences in FASTA format. With variant calling enabled, we use `dipcall` to align the inferred haplotype sequences to the reference with `minimap2` and produce variant calls in VCF format [36, 37]. We then add phase-set identifiers (PS) to the VCF output using linkage evidence (Appendix D.1). Before inference, `DipGenie` v2 preselects 25 diploid panel samples together with the reference haplotype (CHM13 in our experiments). We chose the number of samples empirically. Samples are selected greedily to minimize a cost derived from read-count likelihoods (Appendix D.1). We compute (*w, k*)-minimizers of the reference haplotypes as the targets *S* [55]. Here *k* is the target-string length, and *w* is the number of consecutive *k*-mers in each minimizer window. The defaults are *w* = 25, *k* = 31, *λ* = 1 and a beam width of *K* = 512 states per segment. For chromosome 1, we set *R* = 2140 from the human effective population size and recombination rate (Appendix D.5) [29, 49]. Table A3 lists the main parameters. All experiments ran on an Intel^®^ Xeon^®^ Platinum 8592+ CPU (512 GB memory, 64 cores).

### 3.2 Datasets and experimental design

We evaluated `DipGenie` v2 on chromosome 1 of HG002, the longest human chromosome (248.4 Mb in CHM13 v2.0) [46]. We used the phased HPRC release 2 panel on CHM13 v2.0 [44]. We excluded HG002 because its panel haplotypes are the HG002 Q100 assembly used as phasing truth [25]. The leave-one-out panel contains 230 samples and 2.9 million variant records on chromosome 1 (Appendix E, Table A4). We used the GIAB Illumina paired-end reads (SRA: SRR11321732) and Hi-C reads of HG002, retaining pairs whose two mates aligned to chromosome 1 (Table A5) [28]. We removed duplicate Hi-C pairs with `pairtools` before subsampling [48]. We downsampled each read type separately to nested subsets of 2×, 4 ×, 8 ×, 16× and 32× aligned coverage. We also evaluated all retained pairs (58.7× short reads, 56.2× Hi-C; Total in the tables). To measure the contribution of Hi-C, we ran every method both with short reads and Hi-C and with short reads only. Appendices E and D.3 describe the data preparation and how read pairs become linked observations.

We compared `DipGenie` v2 with two pipelines that genotype and then phase. In `VG + HapCUT2`, VG samples two haplotypes using short-read *k*-mer counts from `KMC` [32, 61]. We call variants from the sampled `haplotypes` with `dipcall` [37]. `PanGenie + HapCUT2` genotypes the panel variants from the short reads with `PanGenie` [15]. Both pipelines then use `HapCUT2` to phase their calls, including indels (`--indels` 1), without changing genotypes [16]. Phasing uses fragments from short reads and Hi-C reads aligned to CHM13 v2.0 with `BWA-MEM2` and restricted to chromosome 1 [63]. Runs without Hi-C use only short-read fragments. We excluded `DipGenie` v1 because its published implementation had not been scaled to whole-chromosome inference. Its dynamic programming transitions can exhibit quartic dependence on the number of reference haplotypes [6]. Table A6 gives the commands and versions.

### 3.3 Evaluation metrics

We evaluated variant-calling accuracy using SNP and SV F1 scores and phasing accuracy using switch and Hamming error rates. The F1 score is the harmonic mean of precision and recall. We computed SNP F1 with `hap.py` and `vcfeval` [10, 33]. We computed F1 for SVs (*≥* 50 bp) with `Truvari refine` using `MAFFT` alignments [19, 20, 31]. We compared the calls with the GIAB v5.0q benchmark, restricting evaluation to the benchmark regions [47].

We follow Cheng et al. in defining the *switch error rate* as the fraction of adjacent pairs of parent-specific markers on a haplotype whose markers come from different parents [9]. It measures local phasing errors. The *Hamming error rate* is the fraction of markers that disagree with the majority parent of their haplotype. It measures whether distant phase blocks are consistently oriented and is about 50% for random orientation. Both rates can also reflect genotype errors and inconsistent orientation across phase-set boundaries. To compute the switch and Hamming error rates, we reconstructed the two haplotypes of each call set with `bcftools consensus` [11]. We used the first and second genotype alleles for the two haplotypes, respectively, regardless of whether the genotype was phased. We masked the reconstructed haplotype sequences outside the GIAB v5.0q small-variant benchmark regions and scored them with `yak trioeval` (Table A6) against parent-specific 31-mers from the HG002 Q100 assembly [25]. `DipGenie` v2’s inferred allele ordering is thus evaluated in the VCF-reconstructed sequences, including heterozygous calls that its phase sets do not link to other calls (Appendix D.1).

### 3.4 Phasing accuracy

#### Local phasing accuracy

With short reads and Hi-C, `DipGenie` v2 has the lowest switch error rate up to 32×. Its rates range from 5.6 to 6.5% and are at most half the switch error rates of either pipeline up to 16× (13.0–24.5%). With all retained reads, `VG + HapCUT2` has the lowest rate (5.6%; Table 1). `DipGenie` v2 infers each haplotype as a mosaic of contiguous subpaths of reference haplotypes. Within each subpath, alleles retain the phase of the selected reference haplotype, even where few reads cover them.

**Table 1.** Accuracy on HG002 chromosome 1 with short reads and Hi-C: SNP and SV precision (Prec), recall (Rec) and F1, switch and Hamming error rates (%), and upper bounds on the approximation ratios for `DipGenie` v2’s total objective (*ρ*(*P*)), coverage score (*ρ*_cov_(*P*)) and linkage score (*ρ*_ph_(*P*)) (Theorem 2, Corollary 1). Column headings omit the argument *P*, the returned pair at each depth. Depth applies separately to short reads and Hi-C; for the Total rows, we use 58.7× short reads and 56.2× Hi-C. Bold marks the highest F1 scores and lowest error rates at each depth.

|  |  | SNP |  |  | SV |  |  | Error (%) |  | Ratio bounds |  |  |
| Depth | Method | Prec | Rec | F1 | Prec | Rec | F1 | Switch | Hamming | *ρ* | *ρ*<sub>cov</sub> | *ρ*<sub>ph</sub> |
|---|---|---|---|---|---|---|---|---|---|---|---|---|
| 2× | VG + HapCUT2 | 0.4495 | 0.3147 | 0.3702 | 0.7565 | 0.4916 | 0.5959 | 16.69 | 49.93 | – | – | – |
|  | PanGenie + HapCUT2 | 0.8136 | 0.7291 | 0.7690 | 0.5406 | 0.5825 | 0.5607 | 24.47 | 49.79 | – | – | – |
|  | DipGenie v2 | 0.9179 | 0.9150 | **0.9165** | 0.8847 | 0.7113 | **0.7886** | **6.49** | **48.47** | 1.037 | 1.051 | 1.018 |
| 4× | VG + HapCUT2 | 0.7775 | 0.7438 | 0.7603 | 0.7721 | 0.6484 | 0.7049 | 22.36 | 49.77 | – | – | – |
|  | PanGenie + HapCUT2 | 0.8880 | 0.8349 | 0.8606 | 0.5662 | 0.6049 | 0.5849 | 24.18 | 49.47 | – | – | – |
|  | DipGenie v2 | 0.9333 | 0.9290 | **0.9311** | 0.8924 | 0.7318 | **0.8042** | **6.29** | **42.76** | 1.029 | 1.035 | 1.020 |
| 8× | VG + HapCUT2 | 0.8762 | 0.9336 | 0.9040 | 0.7957 | 0.7113 | 0.7511 | 19.66 | 45.33 | – | – | – |
|  | PanGenie + HapCUT2 | 0.9418 | 0.9136 | 0.9275 | 0.5845 | 0.6416 | 0.6117 | 20.70 | 37.51 | – | – | – |
|  | DipGenie v2 | 0.9401 | 0.9343 | **0.9372** | 0.8919 | 0.7187 | **0.7960** | **6.37** | **11.21** | 1.025 | 1.027 | 1.023 |
| 16× | VG + HapCUT2 | 0.9359 | 0.9487 | 0.9423 | 0.8411 | 0.7206 | 0.7762 | 13.00 | 14.75 | – | – | – |
|  | PanGenie + HapCUT2 | 0.9603 | 0.9455 | **0.9528** | 0.6067 | 0.6733 | 0.6383 | 14.05 | 17.46 | – | – | – |
|  | DipGenie v2 | 0.9460 | 0.9355 | 0.9407 | 0.8939 | 0.7200 | **0.7976** | **6.25** | **7.49** | 1.024 | 1.024 | 1.025 |
| 32× | VG + HapCUT2 | 0.9510 | 0.9550 | 0.9530 | 0.8369 | 0.7306 | 0.7801 | 7.98 | 6.63 | – | – | – |
|  | PanGenie + HapCUT2 | 0.9619 | 0.9512 | **0.9565** | 0.5948 | 0.6677 | 0.6291 | 8.62 | 7.82 | – | – | – |
|  | DipGenie v2 | 0.9487 | 0.9355 | 0.9420 | 0.8906 | 0.7088 | **0.7893** | **6.05** | **5.70** | 1.023 | 1.024 | 1.020 |
| Total | VG + HapCUT2 | 0.9558 | 0.9584 | 0.9571 | 0.8523 | 0.7262 | 0.7842 | **5.60** | **4.59** | – | – | – |
|  | PanGenie + HapCUT2 | 0.9653 | 0.9538 | **0.9595** | 0.5856 | 0.6683 | 0.6242 | 6.57 | 5.53 | – | – | – |
|  | DipGenie v2 | 0.9499 | 0.9371 | 0.9435 | 0.9032 | 0.7131 | **0.7970** | 5.63 | 4.73 | 1.022 | 1.024 | 1.015 |

#### Orientation of phase blocks

With Hi-C, `DipGenie` v2 has the lowest Hamming error rate up to 32× and orients the phase blocks along the chromosome from 8× . At 2× and 4×, all methods remain close to random orientation (43–50%). At 8× and 16×, `DipGenie` v2’s Hamming error rate is 11.2% and 7.5%, against 37.5–45.3% and 14.7–17.5% for the pipelines. The pipelines reach 6.6–7.8% at 32 ×. With all retained reads, `VG + HapCUT2` has a slightly lower Hamming error rate (4.6%) than `DipGenie` v2 (4.7%). The improvement with depth coincides with increasing linkage evidence. From 2× to 8×, the retained Hi-C pair count increases 4-fold, while the factor weight from pairs separated by at least 10 kb increases 14-fold. We report the weight before confidence scaling for factors with two heterozygous targets in *P* ^rd^ (Table A12).

#### Contribution of Hi-C

With short reads alone, `DipGenie` v2 retains the lowest switch error rate at every depth (5.4–6.1%), with either pipeline’s rate at least 2.7 times as high. However, phase blocks are not consistently oriented: every method has a Hamming error rate of 47–50%, close to random orientation. Removing Hi-C changes every method’s SNP and SV F1 scores by at most 0.009 (Tables 1 and 2). Among Hi-C factors whose two targets are heterozygous in *P* ^rd^, read-pair separations of at least 10 kb account for 23.5–28.5% of the total weight before applying class confidences (Table A12).

**Table 2.** Accuracy on HG002 chromosome 1 with short reads only. For the Total rows, we use 58.7 × short-read coverage. Columns and boldface as in Table 1.

|  |  | SNP |  |  | SV |  |  | Error (%) |  | Ratio bounds |  |  |
| Depth | Method | Prec | Rec | F1 | Prec | Rec | F1 | Switch | Hamming | *ρ* | *ρ*<sub>cov</sub> | *ρ*<sub>ph</sub> |
|---|---|---|---|---|---|---|---|---|---|---|---|---|
| 2× | VG + HapCUT2 | 0.4495 | 0.3147 | 0.3702 | 0.7565 | 0.4916 | 0.5959 | 16.69 | 49.93 | – | – | – |
|  | PanGenie + HapCUT2 | 0.8136 | 0.7291 | 0.7690 | 0.5430 | 0.5843 | 0.5629 | 23.95 | 49.79 | – | – | – |
|  | DipGenie v2 | 0.9191 | 0.9158 | **0.9175** | 0.8863 | 0.7156 | **0.7919** | **6.14** | **48.18** | 1.038 | 1.051 | 1.019 |
| 4× | VG + HapCUT2 | 0.7775 | 0.7438 | 0.7603 | 0.7721 | 0.6490 | 0.7052 | 22.32 | 49.79 | – | – | – |
|  | PanGenie + HapCUT2 | 0.8880 | 0.8349 | 0.8606 | 0.5667 | 0.6055 | 0.5855 | 23.81 | 49.66 | – | – | – |
|  | DipGenie v2 | 0.9326 | 0.9294 | **0.9310** | 0.8892 | 0.7324 | **0.8032** | **5.56** | **49.60** | 1.031 | 1.035 | 1.024 |
| 8× | VG + HapCUT2 | 0.8762 | 0.9336 | 0.9040 | 0.7964 | 0.7113 | 0.7514 | 20.05 | 49.60 | – | – | – |
|  | PanGenie + HapCUT2 | 0.9418 | 0.9136 | 0.9275 | 0.5862 | 0.6434 | 0.6135 | 20.90 | 49.70 | – | – | – |
|  | DipGenie v2 | 0.9383 | 0.9345 | **0.9364** | 0.8947 | 0.7206 | **0.7983** | **5.51** | **48.22** | 1.028 | 1.027 | 1.029 |
| 16× | VG + HapCUT2 | 0.9359 | 0.9487 | 0.9423 | 0.8433 | 0.7231 | 0.7786 | 17.81 | 49.79 | – | – | – |
|  | PanGenie + HapCUT2 | 0.9603 | 0.9455 | **0.9528** | 0.6017 | 0.6658 | 0.6321 | 18.37 | 49.92 | – | – | – |
|  | DipGenie v2 | 0.9455 | 0.9357 | 0.9406 | 0.9061 | 0.7181 | **0.8012** | **5.39** | **49.58** | 1.026 | 1.024 | 1.032 |
| 32× | VG + HapCUT2 | 0.9510 | 0.9550 | 0.9530 | 0.8413 | 0.7337 | 0.7838 | 16.44 | 49.56 | – | – | – |
|  | PanGenie + HapCUT2 | 0.9619 | 0.9512 | **0.9565** | 0.5970 | 0.6721 | 0.6323 | 16.75 | 49.69 | – | – | – |
|  | DipGenie v2 | 0.9480 | 0.9359 | 0.9420 | 0.8929 | 0.7113 | **0.7918** | **5.39** | **47.20** | 1.023 | 1.024 | 1.023 |
| Total | VG + HapCUT2 | 0.9558 | 0.9584 | 0.9571 | 0.8508 | 0.7281 | 0.7847 | 15.42 | 49.64 | – | – | – |
|  | PanGenie + HapCUT2 | 0.9653 | 0.9538 | **0.9595** | 0.5944 | 0.6758 | 0.6325 | 15.92 | 49.62 | – | – | – |
|  | DipGenie v2 | 0.9496 | 0.9375 | 0.9435 | 0.9062 | 0.7162 | **0.8001** | **5.36** | **48.35** | 1.022 | 1.024 | 1.016 |

#### Phasing versus genotype errors

To assess the contribution of phasing errors, we rephased each call set with a truth-guided phase oracle while keeping its genotypes fixed (Table A11). The oracle assigns the true phase to every heterozygous call that matches a heterozygous truth call. Unmatched heterozygous calls retain their phase relative to the preceding matched call. The remaining error can reflect genotype errors and unresolved phase at unmatched heterozygous calls.

The oracle suggests that phasing contributes substantially to the pipelines’ switch error without Hi-C. With all retained reads, rephasing reduces their switch error rates by 58–75% without Hi-C and by 18–34% with Hi-C. For `DipGenie` v2, the reduction is at most 1.26 percentage points at any depth. After truth-guided phasing of the short-read-only calls, `DipGenie` v2’s Hamming error rate is 3.8–4.8% at every depth. For the pipelines, the rate is 13.8–49.9% at 2× and 4 ×, and 2.7–8.3% from 8× . With Hi-C and all retained reads, the observed Hamming error rates are 4.6–5.5%, compared with 3.0–4.5% after truth-guided rephasing.

### 3.5 Variant calling

#### Structural variants

`DipGenie` v2 has the highest SV F1 at every depth, with and without Hi-C (Tables 1 and 2), and its SV F1 varies little with depth (0.7886–0.8042). With both short reads and Hi-C at 2× coverage, its SV F1 already exceeds the SV F1 of either pipeline with all retained reads. Of the two pipelines, `VG + HapCUT2` has the higher SV F1, which rises from 0.5959 at 2× to 0.7842 with all retained reads. `DipGenie` v2 also has the highest SV precision at every depth (0.88–0.91, against at most 0.853). With all retained reads, it makes 122 false-positive SV calls. The corresponding counts are 201 for `VG + HapCUT2` and 753 for `PanGenie + HapCUT2` (Table A9). `DipGenie` v2’s SV recall is the highest up to 8× and within 0.023 of the highest recall at higher depths.

#### SNPs

`DipGenie` v2 has the highest SNP F1 up to 8×, with the largest advantage at low depth. At 2×, its SNP F1 is 0.9165, against 0.7690 for `PanGenie + HapCUT2` and 0.3702 for `VG + HapCUT2` . At sites with few or no reads, it infers alleles from the selected reference haplotypes. At higher depths, `DipGenie` v2’s SNP F1 plateaus. From 16×, both pipelines reach a higher SNP F1 (0.9595 for `PanGenie + HapCUT2` against 0.9435 for `DipGenie` v2 with all retained reads). From 8× to Total, `DipGenie` v2’s SNP false-negative count decreases by 4.4%, compared with 46.5% for `PanGenie + HapCUT2` (Table A9).

### 3.6 Computational performance

Among the three evaluated methods, `DipGenie` v2 requires the most processing time: 1.7–3.6 hours on 64 cores for chromosome 1, compared with 9–44 minutes for `VG + HapCUT2` and `PanGenie + HapCUT2`. Across the stages reported in Tables A7 and A8, `DipGenie` v2 takes 4.9–12.7 times as long as the two pipelines. `DipGenie` v2 spends 58–85% of its inference time in the joint dynamic program (Tables A7 and A8). `DipGenie` v2’s peak resident set size (RSS) ranges from 103 to 131 GiB. By comparison, the pipelines’ peak RSS grows from 40 to 136 GiB with Hi-C. Both pipelines have higher peak RSS than `DipGenie` v2 from 32×. Three implementation choices enable whole-chromosome runs: beam search over segments, parallel evaluation of the transitions within each segment, and parallel constrained refinement with checkpointed traceback (Appendices C.5 and C.6) [22].

### 3.7 Approximation quality

We assessed how close each returned objective value is to the optimum using the instance-specific *a posteriori* certificate from Theorem 2. For every returned pair *P*, the certificate satisfies *ρ*(*P*) *≤* 1.037 with Hi-C and *ρ*(*P*) *≤* 1.038 with short reads only (rounded up). The certified upper bound decreases with depth, to 1.022 with all retained reads. The component ratios satisfy *ρ*_cov_(*P*) *≤* 1.051 and *ρ*_ph_(*P*) *≤* 1.032 (Corollary 1, Appendix B.4). Every returned pair uses 2,137–2,140 recombinations counted toward the bound *R* = 2140, excluding suffix exchanges (Table A12). The certificate applies to the instance actually solved: the preselected panel (Section 3.1), the normalized graph (Section 2.3) and the final stage-2 weights in fixed-point form (Appendix D.4). The guarantee is conditional on the linkage calibration obtained from the stage-1 pair (Section 2.4). It bounds the approximation ratio, not genotype or phasing error rates: at 2×, a near-optimal pair has a Hamming error rate near 50%.

## 4 Discussion

Diploid genome inference requires determining both genotypes and phase. When genotypes are fixed before read-based phasing, linkage introduced during phasing cannot revise them [15, 16, 61]. The path-inference formulations of PHI, `DipGenie` v1 and Andrukhovskyi et al. omit read-pair linkage from their objectives [1, 6, 7]. We formulate FDPI to jointly score *k*-mer coverage and linkage from read pairs and the panel over two mosaic paths under a recombination bound. Observed read *k*-mer counts inform the coverage weights. Suffix exchanges at the selected shared vertices do not count toward the recombination bound. The algorithm tracks reference-haplotype positions to distinguish continuations from recombinations in directed pangenome graphs. We prove FDPI NP-hard and implement a segment-based dynamic program with an *a posteriori* approximation certificate in `DipGenie` v2.

In leave-one-out experiments on HG002 chromosome 1 using the HPRC release 2 panel, we compared `DipGenie` v2 with `VG + HapCUT2` and `PanGenie + HapCUT2`. With short reads and Hi-C, `DipGenie` v2 had the lowest switch and Hamming error rates up to 32× sequencing coverage, the highest SV F1 at every depth and the highest SNP F1 up to 8× . With all retained reads, `VG + HapCUT2` had the lowest switch and Hamming error rates. `DipGenie` v2 reached 11.2% Hamming error at 8× sequencing coverage, whereas both pipelines first reached a rate below 11.2% at 32× . Without Hi-C, `DipGenie` v2 retained the lowest switch error rate at every depth, but no method consistently oriented phase blocks along the chromosome. Truth-guided rephasing suggests that phasing errors contribute substantially to the pipelines’ switch error without Hi-C: with all retained reads, it reduces their rates by 58–75%. Across all evaluated runs, it changes `DipGenie` v2’s switch error rate by at most 1.26 percentage points. Every returned pair had a certified objective approximation ratio of at most 1.038.

Our evaluation is limited to HG002 chromosome 1. `DipGenie` v2 does not explicitly model read-supported novel alleles and has lower SNP F1 than both pipelines from 16×. Its processing time is 4.9–12.7 times the pipelines’ processing time, with a maximum of 3.6 hours on 64 cores for chromosome 1. Future work includes incorporating novel variants into haplotype inference, improving high-depth SNP F1 through better calibration and inference methods, reducing the cost of the joint search, and supporting long reads.

## Acknowledgements

We used GPT-6-Astra and Claude Opus 5.5 to obtain feedback on our problem formulation and algorithms. We also used these tools for code development, code review, and manuscript review.

