## Supplementary document for "Linkage-aware diploid genome inference using pangenome graphs"

### Appendix

### A Graph and domain conventions

The expanded graph represents each reference haplotype as a separate path and uses edge weights to count recombinations [6, 7]. For FDPI, we specify the allowed transitions, give a compact representation of the recombination edges, and show that the recombination bound makes $\mathcal{P}_R^X$ finite. We use $(\mathcal{U}, E_H \cup E_R)$ from Section 2.1, with label $\sigma(\pi(u))$ at each occurrence vertex $u$ (Figure A1). We add a source $\mathsf{s}$ joined to every $u_1^j$ and a sink $\mathsf{t}$ joined from every $u_{|H_j|}^j$, both labelled by the empty string $\varepsilon$. The source and sink edges and $E_H$ have weight 0, and $E_R$ has weight 1. Each mosaic path $P$ therefore corresponds to a source-to-sink walk with the same spelling and total weight $r(P)$. Conversely, removing the source and sink from a source-to-sink walk gives a mosaic path.

When $E_R$ contains every occurrence transition following an edge of $G$, except continuation edges in $E_H$, the number of transitions per edge of $G$ can be quadratic in $|\mathcal{U}|$. To reduce the number of edges used to represent $E_R$, we replace direct recombination edges with paths through auxiliary vertices. For each $v \in V$, we add two new vertices $o_v$ and $\iota_v$, both labelled by the empty string $\varepsilon$, and the following edge sets:

$$\{(u, o_{\pi(u)}) : u \in \mathcal{U}\}, \tag{A1}$$

$$\{(o_v, \iota_{v'}) : (v, v') \in E\} \cup \{(\iota_{\pi(u)}, u) : u \in \mathcal{U}\}. \tag{A2}$$

We assign weight 1 to the edges in Equation (A1) and weight 0 to the edges in Equation (A2). Together with the continuation, source and sink edges, the auxiliary representation uses $O(|\mathcal{U}| + |E| + |V|) = O(|\mathcal{U}|)$ edges, since the panel covers every vertex and edge of $G$. An auxiliary walk $u \to o_{\pi(u)} \to \iota_{\pi(u')} \to u'$ exists if and only if $(\pi(u), \pi(u')) \in E$, and has weight 1. If $(u, u') \in E_H$, we replace the redundant auxiliary walk by the continuation edge of weight 0. After replacing all redundant auxiliary walks, the total weight equals $r(P)$ for the corresponding mosaic path $P$. Conversely, every mosaic path $P$ has an auxiliary representation of weight $r(P)$. Thus both representations admit the same mosaic paths, and hence the same spellings, under any recombination bound. For a restricted set $E_R$, we retain its explicit recombination edges.

The weight-0 subgraph is acyclic: no weight-0 edge enters an $o_v$, and the continuation edges advance along finite reference-haplotype chains. Therefore every cycle in the expanded graph has positive weight. A traversal of a cycle in $G$ along consecutive positions of one reference haplotype uses only continuation edges, but visits distinct occurrence vertices and is not a cycle in the expanded graph.

For any allowed set $E_R$, a mosaic path $P$ consists of at most $r(P) + 1$ subpaths of reference haplotypes (Section 2.1), so $|P| \leq (r(P) + 1) \max_{j \in [m]} |H_j|$. Under $r(P_1) + r(P_2) \leq R$, only finitely many pairs are possible, and each pair has finitely many exchange-point sets. Hence $\mathcal{P}_R^X$ is finite. The set $\mathcal{P}_R^X$ contains $(H_1, H_1)$ because $m \geq 1$, $r(H_1) = 0$ and no exchanges are required.

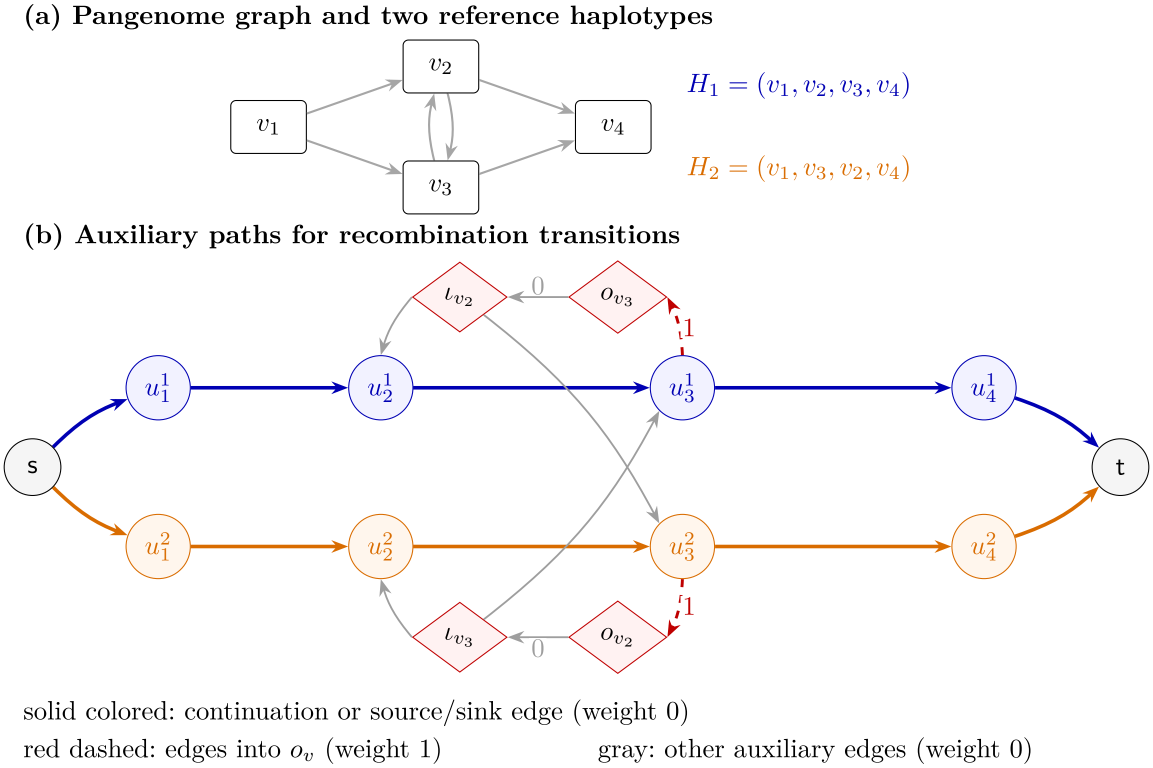

**Fig. A1:** Occurrence expansion of a directed graph. Colored edges (weight 0) are continuation edges or edges incident to the source or sink. Here $u_i^j$ is position $i$ of reference haplotype $H_j$ (Section 2.1); a recombination leaves an occurrence of $v$ through auxiliary vertex $o_v$ and enters an occurrence of $v'$ through auxiliary vertex $\iota_{v'}$ along the edge $(v, v')$ of $G$, using the edges in Equations (A1) and (A2). Only selected auxiliary edges for $(v_2, v_3)$ and $(v_3, v_2)$ are shown. The cycle $u_2^2 \to u_3^2 \to o_{v_2} \to \iota_{v_3} \to u_2^2$ has recombination cost 1.

### B Proofs

Table A1 maps each formal result of Section 2 to its proof.

**Table A1:** Formal results and their proofs.

| Result | Statement | Proof |
| --- | --- | --- |
| Theorem 1 | FDPI is NP-hard | Appendix B.1 |
| Lemma 1 | Exchanges preserve the coverage score | Appendix B.2 |
| Lemma 2 | Segment-DP feasibility and optimality | Appendix B.3 |
| Theorem 2 | *A posteriori* certificate | Section 2.5 |
| Corollary 1 | Component ratios | Appendix B.4 |

#### B.1 Proof of NP-hardness

*Proof.* We give a polynomial-time reduction from Directed Hamiltonian Path, adapting the layered construction and padded binary encoding of Chandra et al. [7]. Let $G_H = ([n], F)$, with $F \subseteq [n]^2$, be the input directed graph, with $n \geq 1$. We use $\Sigma = \{0, 1\}$, in which 0 and 1 are complements.

*Labels.* Let $\ell = \lceil \log_2(n+2) \rceil + 1 \geq 3$. For $i \in [n+2]$, let $p_i$ be the $\ell$-bit binary representation of $i - 1$, which begins with 0, and let

$$c_i = p_i\, 0^\ell 1, \qquad |c_i| = 2\ell + 1,$$

where $0^\ell$ denotes $\ell$ zeros. The strings $c_i$ are distinct. Consider a concatenation of such strings and a window of length $2\ell + 1$ starting $q \in [2\ell]$ letters after the start of one of them. If $q \leq \ell$, the final 1 of that string lies at window position $2\ell + 1 - q \in [\ell + 1, 2\ell]$, where every $c_i$ has 0. If $q > \ell$, the window ends in the padding $0^\ell$ of the next string, whereas every $c_i$ ends with 1. Hence every occurrence of $c_i$ is one complete string of the concatenation. No $c_i$ contains $1^\ell$, and since every $c_i$ begins with 0, no $1^\ell$ crosses the boundary between two strings. Every $\mathrm{rc}(c_i)$ begins with $01^\ell$ and therefore does not occur.

*Instance.* The graph has the vertices $V = \{\mathsf{s}, \mathsf{t}\} \cup \{v_{i,j} : i, j \in [n]\}$, where the vertices $v_{i,j}$ with equal $j$ form layer $j$, and the edges

$$\begin{aligned} E = {} & \{(\mathsf{s}, v_{i,1}) : i \in [n]\} \cup \{(v_{i,n}, \mathsf{t}) : i \in [n]\} \\ & \cup \{(v_{i,j}, v_{i',j+1}) : (i, i') \in F,\ j \in [n-1]\}. \end{aligned}$$

Every edge advances one layer, so $G$ is acyclic. We set $\sigma(v_{i,j}) = c_i$, $\sigma(\mathsf{s}) = c_{n+1}$ and $\sigma(\mathsf{t}) = c_{n+2}$. The panel $\mathcal{H}$ contains the two-vertex walk $(v, v')$ for every edge $(v, v') \in E$ and the one-vertex walk $(v)$ for every $v \in V$, and $E_R$ contains every transition between occurrences that follows an edge of $G$, except those in $E_H$. The targets are $\mathcal{S} = \{c_i : i \in [n]\}$, with $\theta_s = 1$ and $(h_s, t_s, a_s) = (1, 0, 0)$, and we set $\mathcal{V}_X = \mathcal{E} = \emptyset$, $\lambda = 0$, $R = 2(n+1)$ and $\vartheta = n$. Thus $\mathrm{obj}(P)$ is the number of targets present on both paths, and $\mathcal{P}_R^X$ consists of the pairs of mosaic paths with $r(P_1) + r(P_2) \leq R$ (Figure A2). The graph has $n^2 + 2$ vertices, $2n + (n-1)|F|$ edges, $|E| + |V|$ reference haplotypes and $2|E| + |V|$ occurrences, and each label has length $O(\log n)$. Hence the instance has size polynomial in $n$ and is constructed in time polynomial in $n$.

*One path.* We show that a mosaic path contains every target if and only if it follows a Hamiltonian path of $G_H$.

($\Leftarrow$) Let $(i_1, \ldots, i_n)$ be a Hamiltonian path of $G_H$, and let $P_H = (\mathsf{s}, v_{i_1,1}, \ldots, v_{i_n,n}, \mathsf{t})$, a path in $G$. Consider the reference haplotypes corresponding to the edges of $P_H$, in order. We start at the first position of the first haplotype, then visit the last position of each haplotype. The resulting mosaic path uses one continuation edge and $n$ recombination edges. It spells the labels of $P_H$ and therefore contains every target.

($\Rightarrow$) The vertices $\pi(P[1]), \ldots, \pi(P[|P|])$ of a mosaic path $P$ form a walk in $G$, because edges in $E_H$ and $E_R$ follow edges of $G$. If $P$ contains every target, then, since every occurrence of $c_i$ is a complete label and only the vertices $v_{i,j}$ have label $c_i$, the walk visits a vertex with first index $i$ for every $i \in [n]$. Every edge advances one layer, so the walk visits at most one vertex per layer. Hence it visits exactly one vertex $v_{i_j,j}$ in each layer $j \in [n]$, with $i_1, \ldots, i_n$ distinct, and $(i_j, i_{j+1}) \in F$ for $j \in [n-1]$ by the definition of $E$. Thus $(i_1, \ldots, i_n)$ is a Hamiltonian path of $G_H$.

*Two paths.* A pair satisfies $\mathrm{obj}(P) \geq \vartheta = n$ if and only if both of its paths contain every target. If $G_H$ has a Hamiltonian path, two copies of the mosaic path constructed above form a pair with $2n \leq R$ recombinations and $\mathrm{obj}(P) = n$. Conversely, if $\mathrm{obj}(P) \geq n$, then $P_1$ contains every target, so $G_H$ has a Hamiltonian path. Theorem 1 follows. □

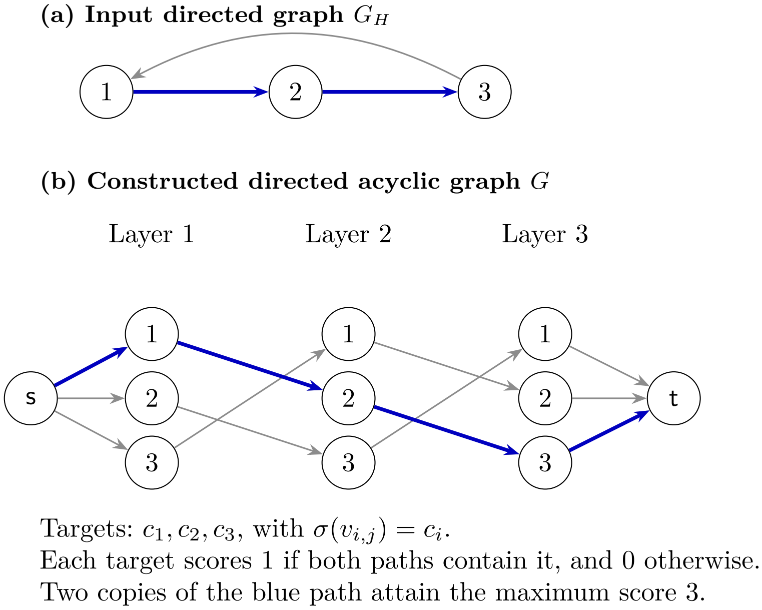

**Fig. A2:** The reduction in Theorem 1, adapting the layered construction of Chandra et al. [7]. (a) The blue path is a Hamiltonian path of $G_H$: it visits each vertex exactly once. (b) Index $i$ in layer $j$ denotes vertex $v_{i,j}$ with binary label $\sigma(v_{i,j}) = c_i$. Each layer contains a copy of every vertex in (a), and edges between consecutive layers follow the edges in (a). The blue path is $P_H$, the path in $G$ that follows the Hamiltonian path in (a). The source $\mathsf{s}$ and sink $\mathsf{t}$ have distinct binary labels that are not targets. All vertex labels use the binary alphabet $\{0, 1\}$ (Appendix B.1). The reference haplotypes (not shown) comprise one two-vertex walk per edge and one single-vertex walk per vertex. A pair scores 3 exactly when both paths contain all three targets; their vertex indices then give Hamiltonian paths in (a).

#### B.2 Proof of the exchange lemma

*Proof.* If $X = \emptyset$, the claim is immediate. Otherwise, we first consider one exchange point, after $P_1[i_q]$ and $P_2[i'_q]$. A target occurrence ending in a suffix either lies entirely within the suffix or uses at most $k - 1$ letters of the preceding prefix. The exchange appends the suffix unchanged to the prefix of the other path, and the preceding letters agree on both paths by assumption. Hence the occurrence remains at the same ending position within the exchanged suffix. Swapping the suffixes back reverses the mapping of occurrences, so it is a bijection. Occurrences ending in a prefix are unchanged, and the argument also applies to reverse complements, which have the same length. We now apply the exchanges at the points of $X$ from last to first. Later exchanges leave the prefixes at earlier points unchanged, so the same argument applies at every step. The resulting subpaths alternate exactly as in $\mathrm{ex}_X(P)$. Thus every occurrence remains associated with the original subpath in which it ends, although the exchange may assign the subpath to the other path.

We now show that the coverage contribution of each target is unchanged. If $h_s = t_s$ and $\theta_s = 1$, the term of $s$ in Equation (3) equals $h_s[d_s \geq 1] + a_s[d_s = 0]$, which only depends on whether $s$ occurs on some path, and is preserved by the bijection. Otherwise, the lemma's second assumption requires every occurrence of $s$ to end in $P_{1,q}$ or $P_{2,q}$ for one index $q$. The two subpaths are either retained on their original paths or swapped. The bijection therefore preserves or swaps the two occurrence counts, and hence the indicators $(\chi_1(s), \chi_2(s))$ for every threshold $\theta_s$. Their sum $d_s$ is unchanged, so the coverage contribution is unchanged. Summing over targets gives $\mathrm{obj}_{\mathrm{cov}}(\mathrm{ex}_X(P)) = \mathrm{obj}_{\mathrm{cov}}(P)$. □

##### B.3 Proof of the segment-DP lemma

*Proof. Feasibility.* Let $P = (P_1, P_2)$ be the pair of paths specified by $z_1, \ldots, z_B$, with $\sum_{b=2}^{B} c(z_{b-1}, z_b) \leq R$. If $B = 1$, the selected pair consists of two complete reference haplotypes and is feasible without recombinations or exchanges. For $B > 1$, we set $\delta_1 = 1$ and choose orientations $\delta_b \in \{1, -1\}$ successively for $b = 2, \ldots, B$. We construct a pair $Q = (Q_1, Q_2)$ whose index pair in segment $b$ is $z_b$ when $\delta_b = 1$ and $\bar{z}_b = (z_{b2}, z_{b1})$ otherwise. The number of recombinations at a cut is the Hamming distance between the consecutive oriented index pairs. Exchanging the two components of each index pair leaves the Hamming distance unchanged. Thus, given $\delta_{b-1}$, we can choose $\delta_b$ to attain the minimum $c(z_{b-1}, z_b)$ in Equation (7). To verify the transitions, let $v'$ be the shared vertex immediately before a cut in the normalized graph: either the original vertex or its prefix vertex after subdivision. Continuing on the same reference haplotype uses an edge in $E_H$. A switch from $H_j$ to $H_{j'}$, $j \neq j'$, joins the occurrence of $v'$ on $H_j$ to the occurrence immediately after $v'$ on $H_{j'}$. The transition follows an edge of the normalized graph and belongs to $E_R$ by the assumption on $E_R$ in Section 2.1. Each path starts at the first position of a reference haplotype and ends at the last position of a reference haplotype, as required for mosaic paths. Let $X$ contain the pair of positions in $Q_1$ and $Q_2$ immediately before cut $b - 1$ whenever $\delta_b \neq \delta_{b-1}$. Both paths traverse the selected shared vertices in order, and each path spells at least one letter on each side of every cut. Thus $X$ is a set of exchange points of $Q$. Exchanging the suffixes at $X$ gives $P$. Each transition of $P$ at a cut also follows an edge of the normalized graph and therefore belongs to $E_H \cup E_R$. Since $r(Q_1) + r(Q_2) = \sum_{b=2}^{B} c(z_{b-1}, z_b) \leq R$, Equation (5) gives $\mathrm{ex}_X(Q) \in \mathcal{P}_R^X$.

*Coverage preservation.* If $B = 1$, there are no exchange points. Otherwise, let $\sigma_b$ be the common string of $k - 1$ letters before cut $b \in [B - 1]$ on the reference haplotypes. For $k = 1$, $\sigma_b$ is the empty string, so no preceding letters are required. For $k > 1$, we show by induction that $\sigma_b$ also precedes cut $b$ on each inferred path $P_j$. The first segment follows a reference haplotype from its start, so the claim holds at cut 1. For $b > 1$, if segment $b$ has at least $k - 1$ letters, its last $k - 1$ letters agree with the last $k - 1$ letters of $H_{z_{bj}}$ before cut $b$, namely $\sigma_b$. If segment $b$ has fewer than $k - 1$ letters, the induction hypothesis gives $\sigma_{b-1}$ as the string of $k - 1$ letters before segment $b$ on both $P_j$ and $H_{z_{bj}}$. Appending the string spelled by segment $b$ to $\sigma_{b-1}$ therefore gives a string ending in $\sigma_b$. We now consider a target occurrence ending in segment $b$. It either lies within the segment or, if $b > 1$, begins in the $k - 1$ letters before cut $b - 1$. In either case, its letters agree with the corresponding letters of the reference haplotype selected for segment $b$. Conversely, every target occurrence ending in segment $b$ of the selected reference haplotype is present on the inferred path. The counts of target occurrences ending in segment $b$ therefore agree between $P_j$ and $H_{z_{bj}}$, including reverse-complement matches. A target with $h_s \neq t_s$ or $\theta_s > 1$ is confined to one segment. For any subset of the selected cuts, all occurrences of the target on $P_1$ and $P_2$ therefore end in subpaths $P_{1,q}$ and $P_{2,q}$ with the same index $q$. Both assumptions of Lemma 1 hold, so the exchanges preserve the coverage score.

*Optimality within the segment domain.* Each scored factor depends only on the presence indicators of its targets. A factor in $\mathcal{F}_b$ is evaluated at the last segment in which any of its targets can have a presence indicator of 1. Later segments cannot change the presence indicators used to evaluate the factor. Factors whose targets have presence indicators 0 in every segment under every index pair are evaluated at initialization. Thus $\mathcal{F}_1, \ldots, \mathcal{F}_B$, together with the factors assigned to initialization, partition the scored factors. Each factor is scored once.

After segment $b$, the common frontier domain consists exactly of the targets that can have a presence indicator of 1 in at least one of segments $1, \ldots, b$ under some index pair and are needed by a factor scored after $b$. For each target $s$ in the frontier domain, the two components of $\eta(s)$ are the Boolean OR of its segment presence indicators on $P_1$ and $P_2$, respectively, over segments $1, \ldots, b$. An omitted entry represents $(0, 0)$, and the frontier before segment 1 is empty. To extend a state with preceding frontier $\eta'$, we first form $\tilde{\eta} = \eta' \vee \chi_b(z)$. The score increment $\Delta_b(\eta', z)$ is the sum of the values of the factors in $\mathcal{F}_b$ evaluated on $\tilde{\eta}$; $\mathrm{update}_b(\eta', z)$ then restricts $\tilde{\eta}$ to the frontier domain after segment $b$. Every factor is therefore evaluated using the final presence indicators of its targets. For $\theta_s = 1$, $\chi_j(s)$ is the Boolean OR of the segment indicators on $P_j$. For $\theta_s > 1$, all occurrences end in one segment, so the threshold is applied to the full occurrence count in the containing segment. The resulting presence indicators are retained until all factors involving $s$ have been scored. Targets sharing a frontier variable (Appendix C.1) have identical presence indicators after threshold evaluation in every segment, hence identical presence indicators on every segment-domain pair. The frontier therefore contains all the information from the prefix needed by unscored factors.

We now prove the recurrence correct by induction on $b$. At $b = 1$, the state for each first index pair with $z_{11} \leq z_{12}$ has recombination cost 0 and score equal to the sum of the values of the factors in $\mathcal{F}_1$ and the constant factors. All other states have value $-\infty$, so the initialization is correct. Assume the claim holds after segment $b-1$. For a transition from $(r', z', \eta')$ to $(r, z, \eta)$, $r = r' + c(z', z)$ and $\eta = \mathrm{update}_b(\eta', z)$, with $r' \in \{0, \ldots, R\}$ and $z' \in [m]^2$. Every prefix pair satisfying $z_{11} \leq z_{12}$ and ending in $(r, z, \eta)$ arises from a preceding state satisfying the transition conditions. Conversely, every finite value considered in Equation (8) is attained by a prefix pair extended from a feasible preceding state. Prefix pairs with equal $(r', z', \eta')$ admit the same extensions with the same score increments. Retaining only a prefix pair of maximum score for each preceding state therefore preserves the maximum score attainable at each new state. The recurrence adds exactly $\varDelta_b(\eta', z)$, the total value of the factors in $\mathcal{F}_b$. Thus $D_b[r, z, \eta]$ equals the maximum prefix score among pairs with $z_{11} \leq z_{12}$ ending in $(r, z, \eta)$, completing the induction. At $b = B$, every factor is scored and the frontier is empty. Exchanging the two entire paths preserves every factor value and the total recombination cost. Restricting the first index pair to $z_{11} \leq z_{12}$ therefore preserves the optimal objective value. Maximizing $D_B[r, z, \emptyset]$ over $r \leq R$ and $z \in [m]^2$ therefore returns a pair $P$ maximizing $\mathrm{obj}(P)$ (Equation (6)) among the pairs represented by sequences satisfying the lemma's recombination bound. $\square$

##### B.4 Certificate details

**Corollary 1 (Component ratios).** *For the returned pair $P$, using the final stage-2 weights, define*

$$\rho_{\mathrm{cov}}(P) = \frac{U_{\mathrm{cov}}}{\mathrm{obj}_{\mathrm{cov}}(P)} \textit{ if } \mathrm{obj}_{\mathrm{cov}}(P) > 0, \qquad \rho_{\mathrm{ph}}(P) = \frac{U_{\mathrm{ph}}}{\lambda T\,\overline{C}(P)} \textit{ if } \lambda T\,\overline{C}(P) > 0.$$

*For every $Q \in \mathcal{P}_R^X$, $\mathrm{obj}_{\mathrm{cov}}(Q) \leq \rho_{\mathrm{cov}}(P)\,\mathrm{obj}_{\mathrm{cov}}(P)$ and $\overline{C}(Q) \leq \rho_{\mathrm{ph}}(P)\,\overline{C}(P)$ whenever the corresponding ratio is defined; if both are defined, $\rho(P) \leq \max\{\rho_{\mathrm{cov}}(P), \rho_{\mathrm{ph}}(P)\}$.*

*Proof.* By Equation (3), each target contributes at most $\max\{h_s, t_s, a_s\}$. When $\mathrm{obj}_{\mathrm{cov}}(P) > 0$, we therefore have $\mathrm{obj}_{\mathrm{cov}}(Q) \leq U_{\mathrm{cov}} = \rho_{\mathrm{cov}}(P)\,\mathrm{obj}_{\mathrm{cov}}(P)$. If $\lambda T\,\overline{C}(P) > 0$, then $W > 0$ and $U_{\mathrm{ph}} = \lambda T$, so $\rho_{\mathrm{ph}}(P) = 1/\overline{C}(P)$. Thus $\overline{C}(Q) \leq 1 = \rho_{\mathrm{ph}}(P)\,\overline{C}(P)$. If both ratios are defined, substituting their definitions gives

$$\rho(P) = \frac{\mathrm{obj}_{\mathrm{cov}}(P)}{\mathrm{obj}(P)}\,\rho_{\mathrm{cov}}(P) + \frac{\lambda T\,\overline{C}(P)}{\mathrm{obj}(P)}\,\rho_{\mathrm{ph}}(P).$$

The two coefficients are positive and sum to 1, so the weighted average is at most $\max\{\rho_{\mathrm{cov}}(P), \rho_{\mathrm{ph}}(P)\}$. $\square$

*Exact certificate evaluation.* We use integer arithmetic to avoid floating-point roundoff in the certificate computation. Coverage weights are multiples of $1/1024$ (Appendix D.4), and phase weights and $\lambda$ are rational. Multiplying the objective function and its upper bound $U$ by the same positive integer that clears all denominators preserves the set of maximizing pairs and the ratio $\rho(P) = U/\,\mathrm{obj}(P)$ when $\mathrm{obj}(P) > 0$. The resulting certificate is exact for the final rounded weights. Before reporting, we recompute target presence indicators on the two output haplotype sequences, check agreement with the search's presence indicators, and recompute $\mathrm{obj}(P)$.

### C Search and implementation

The recurrence in Section 2.3 is exact on the segment domain when all states are retained. For chromosome-scale inference, we combine state reductions and completion bounds with beam search. We then refine the returned pair, using parallel computation and checkpointed traceback to reduce processing time and memory requirements.

#### C.1 State space and reductions

The segment restriction avoids tracking every target's occurrence count throughout the graph. To bound the number of states in a direct search, we first consider pairs satisfying the recombination bound before suffix exchanges. We use a string-matching automaton built from the target strings and their reverse complements, with state set $\mathcal{Q}$. For each path, a dynamic program on $(\mathcal{U}, E_H \cup E_R)$ stores the current occurrence and the automaton state. It also stores the occurrence count of each target $s$ along each path prefix, capped at $\theta_s$. The direct dynamic program has up to $(R+1)|\mathcal{U}|^2|\mathcal{Q}|^2 \prod_s (\theta_s+1)^2$ states, which is exponential in $|\mathcal{S}|$. Allowing suffix exchanges would also require representing the admissible exchange points.

On the segment domain, the frontier retains only the target presence indicators needed by unscored factors. For the complexity bounds below, let $|\eta|$ be the maximum number of targets in a frontier domain over all segments (Section 2.3). Each target has four possible pairs of presence indicators. With $m$ reference haplotypes and $B$ segments, the exact recurrence (8) therefore makes $O(B(R+1)m^4\,4^{|\eta|})$ transitions.

**State reductions.** Targets with identical presence indicators in every segment and on every reference haplotype share one frontier variable. We retain their factors and merge equal factors by adding their weights. We also omit a target from the search when it is present on every reference haplotype in one common segment and has no incident phase factor. Each omitted target contributes the constant $h_s$, which we add back to the returned score and the upper bound for the segment-domain optimum. Segments in which no target occurs affect no factor. The search skips them, and each skipped segment receives the index pair of the preceding searched segment, or of the first searched segment if none precedes it. Scores are unchanged. Composing two minimum-cost matchings gives a matching between the outer index pairs with cost at most the sum of the two costs, so $c$ satisfies the triangle inequality. The minimum recombination cost is unchanged, so the segment-domain optimum is preserved. If no segment remains, all factors are constant, and any pair of complete reference haplotypes is optimal on the segment domain.

#### C.2 Completion bounds

We rank each prefix pair by its score plus an upper bound on the additional score attainable by extending the pair to the final segment. We record the resulting bound for each discarded state. The maximum of the recorded bounds and the returned score bounds the segment-domain optimum. The final certificate uses $U$ over all of $\mathcal{P}_R^X$ (Section 2.5).

An unscored coverage term is bounded by $\max\{h_s, t_s, a_s\}$. An unscored phase factor is bounded by its objective coefficient, since $\phi_g \leq 1$. Summing the individual factor bounds over factors scored after segment $b$ gives an admissible bound on the remaining score, without imposing the recombination constraint [26]. To account for the recombination constraint, let $\varDelta_b^\circ(z)$ be the sum of the values of factors in $\mathcal{F}_b$ whose targets are confined to segment $b$. The score $\varDelta_b^\circ(z)$ depends only on reference-haplotype index pair $z$. Let $\xi \in \mathbb{R}_{\geq 0}$ be a Lagrange multiplier on the recombination constraint [24]. For a prefix pair ending in index pair $z$ at segment $b$, let $\mathcal{B}_b(z)$ be the maximum score from the remaining $\varDelta^\circ$ terms after subtracting $\xi$ per recombination. The maximization defining $\mathcal{B}_b(z)$ does not enforce the remaining recombination bound. We use $z'$ for the index pair at segment $b-1$ and $z$ for the index pair at segment $b$. We initialize at $B$ and compute backwards for $b = B, B-1, \ldots, 2$:

$$\mathcal{B}_B(z) = 0, \qquad \mathcal{B}_{b-1}(z') = \max_{z \in [m]^2} \left\{ \varDelta_b^\circ(z) + \mathcal{B}_b(z) - \xi\, c(z', z) \right\}. \tag{A3}$$

When $B = 1$, only the initialization is needed. Let $\mathcal{B}_b^\circ$ be the sum of the individual upper bounds for factors scored after segment $b$ that are not included in any $\varDelta_{b'}^\circ$. Empty sums are 0. For a prefix pair through segment $b$, we denote its accumulated score by $\mathrm{obj}_b$. As in Section 2.3, the score sums the values of the factors in $\mathcal{F}_1, \ldots, \mathcal{F}_b$ and the constant factors added at initialization. If the prefix pair ends in index pair

$z$ with recombination cost $r \leq R$, every feasible completed pair extending it has objective value at most $\operatorname{obj}_b + \mathcal{B}_b(z) + \xi(R - r) + \mathcal{B}_b^\circ$. A feasible extension uses at most $R - r$ additional recombinations, so $\xi(R - r)$ is at least the penalty subtracted from its score. We also add the prefix score $\operatorname{obj}_b$ to the sum of the individual factor bounds, which ignores the recombination constraint. We use the smaller of the two bounds on the total score. Consequently, prefixes at segment $b$ with equal $\operatorname{obj}_b$, $r$ and $z$ receive the same bound even when their frontiers differ. To evaluate one backward step, we write $z' = (j_1', j_2')$, $z = (j_1, j_2)$, $\bar{z} = (j_2, j_1)$ and $\Delta^+(z) = \Delta_b^\circ(z) + \mathcal{B}_b(z)$,

$$\max_z \{\Delta^+(z) - \xi\, c(z', z)\} = \max_z \bigl\{\max\{\Delta^+(z), \Delta^+(\bar{z})\} - \xi\bigl([j_1' \neq j_1] + [j_2' \neq j_2]\bigr)\bigr\},$$

so each step of Equation (A3) is a symmetrization followed by two separable max-plus scans, taking $O(m^2)$ instead of $O(m^4)$ time over the $m^2$ index pairs. The two scans are a max-plus analogue of the sum-product transition optimization in `MaCH`'s diploid Li–Stephens hidden Markov model [40]. We choose $\xi$ by bisection over integer values, testing at most 16 values. At each step, we maximize the sum of the $\Delta^\circ$ terms minus recombination penalties and compare the maximizing sequence's recombination count with $R$. We skip the bisection when $\xi = 0$ already gives at most $R$ recombinations. We retain the tested value of $\xi$ with the smallest upper bound. We store the tables $\mathcal{B}_b$ at intervals of $\lfloor \sqrt{B} \rfloor$ segments and recompute intermediate tables, as in checkpointed alignment [22]. The recomputation gives the same completion bounds using $O(m^2 \sqrt{B})$ space and $O(Bm^2)$ time.

To reduce the effect of pruning order, we also search from segment $B$ toward segment 1. Reversing the segment order preserves target presence indicators, factor values and recombination costs, and hence the segment-domain optimum. We skip the reverse search when the forward bound equals the forward score. Otherwise, we return the pair with the higher objective value, choosing the forward pair on ties. The reported segment-domain bound is the smaller of the two directions' bounds.

##### C.3 Stage-1 constrained refinement

In stage 1, we refine the pair returned by the segment dynamic program to improve its objective value. Changing the selected reference haplotypes can add recombinations at adjacent cuts, so we constrain the total recombination cost to at most $R$. We first group maximal sequences of consecutive segments with equal index pairs into *runs*. In a second pass, we also split runs longer than 256 segments. For each pass, let $\mathcal{R}$ be the resulting set of runs, numbered in segment order, with $|\mathcal{R}| \leq B$. A reorientation move exchanges the subpaths of the two inferred paths within selected runs. We build a graph whose vertices are runs and whose edges join runs connected by phase factors. Each edge has weight equal to the absolute value of the sum of its factors' signed weights. We use a maximum spanning forest of this graph to orient the runs: the sign of the sum on each forest edge determines the relative orientation of its two runs. We also consider single-run and interval exchanges using the same summed signed weights. The move leaves the total recombination cost unchanged. We accept the reoriented pair only if its objective value is higher than that of the current pair.

To update the reference-haplotype choices, the refinement optimizes an additive surrogate objective. For run $i \in [|\mathcal{R}|]$ and index pair $z \in [m]^2$, the score $\nu_i(z) \in \mathbb{Q}$ includes the coverage-term values for targets confined to run $i$ and the phase-factor values between the confined targets. A phase factor that joins such a target to a target outside run $i$ enters only as a signed linear term in the orientation of run $i$, with the other target oriented as the reorientation move proposes. Targets that span several runs contribute only through such linear terms. For $z' = (j_1', j_2')$ and $z = (j_1, j_2)$ in $[m]^2$, we define the ordered recombination cost $c^{\mathrm{ord}}(z', z) = [j_1' \neq j_1] + [j_2' \neq j_2]$. Let $D_i^{\mathrm{rep}}[r, z]$ be the maximum surrogate score through run $i$, ending in index pair $z$, with exactly $r \in \{0, \ldots, R\}$ recombinations [30]. We initialize $D_1^{\mathrm{rep}}[0, z] = \nu_1(z)$ for every $z \in [m]^2$ and set $D_1^{\mathrm{rep}}[r, z] = -\infty$ for $r > 0$. For $i \in \{2, \ldots, |\mathcal{R}|\}$, we maximize over preceding indices $r' \in \{0, \ldots, R\}$ and $z' \in [m]^2$:

$$D_i^{\mathrm{rep}}[r, z] = \nu_i(z) + \max_{\substack{r', z': \\ r' + c^{\mathrm{ord}}(z', z) = r}} D_{i-1}^{\mathrm{rep}}[r', z'].$$

An empty maximum has value $-\infty$. We select a terminal state maximizing $D_{|\mathcal{R}|}^{\mathrm{rep}}[r, z]$ over $r \in \{0, \ldots, R\}$ and $z \in [m]^2$, so the returned pair uses at most $R$ recombinations. Since $c^{\mathrm{ord}}$ is never smaller than $c$, every refined pair is feasible and the certificate remains valid. For each $r$, we compute the $m^2$ destination scores in $O(m^2)$ work using row and column maxima over the reference-haplotype index pairs. The computations for different

$r$ use a parallel for loop. Because the surrogate differs from the objective, the refined pair is rescored with the full objective and replaces the current pair only if its objective value is higher.

##### C.4 Stage-2 exchange search

Stage 2 refines phase while retaining the two reference haplotypes selected in each segment of the stage-1 pair $\widehat{P}$. It changes only the segment orientations $\delta_b$ (Appendix B.3). Up to swapping the two entire paths, the segment reorientations are suffix exchanges at shared vertices. Before the search, we recompute $\mathrm{obj}^{(2)}(\widehat{P})$ using the final stage-2 weights (Section 2.4). For factors whose targets are each confined to a single segment, the stage-2 objective is pairwise in the segment orientations $\delta_b$. With $d_s$ fixed, $\phi_g$ varies only through $\tau_g \delta_{s_g} \delta_{s'_g}$ for two heterozygous endpoints. A target whose string occurs in several segments has $\theta_s = 1$ under the segment-domain restrictions. Its presence indicator $\chi_j(s)$ is the Boolean OR of the segment indicators on $P_j$. Phase factors can therefore depend on the orientations of more than two segments. A heuristic maximum-sum interval scan on the signed graph of the pairwise phase terms between segments proposes exchanges of consecutive segments. We score each proposal by its exact change in the stage-2 objective over all affected factors and accept it only if the objective increases. Each round scores at most 512 proposals in decreasing order of their surrogate gain, and the scan stops after 24 rounds or after a round without an accepted move. Cut $b - 1$ is an *exchange boundary* if $c^{\mathrm{ord}}(z_{b-1}, z_b) > c(z_{b-1}, z_b)$. A second pass then tests, for each exchange boundary, the exchange of the segments up to the next exchange boundary, or to the last segment. Such an interval exchange removes two boundaries, whereas a suffix exchange removes one. We accept it if the objective does not decrease, and we repeat this pass at most 8 times. There are at most $2^B$ orientation assignments. Every applied move either increases $\mathrm{obj}^{(2)}(P)$ or keeps its value and decreases the number of exchange boundaries, so no assignment can be revisited and the search terminates. The local search need not find a global optimum. For an index pair $z = (j_1, j_2)$, we write $\bar{z} = (j_2, j_1)$. Equation (7) gives $c(\bar{z}', z) = c(z', z) = c(z', \bar{z})$ for all $z', z \in [m]^2$, so reorienting segments keeps $\sum_{b=2}^{B} c(z_{b-1}, z_b) \leq R$. By Lemma 2, every intermediate pair lies in $\mathcal{P}_R^X$. The admissible suffix exchanges preserve coverage by Lemma 1, and swapping the two entire paths leaves every target's $d_s$ unchanged. Hence every candidate has the same coverage score as $\widehat{P}$ under the fixed stage-2 weights.

##### C.5 Parallel transition rows and selection

We parallelize read mapping, evidence construction, panel preselection and constrained refinement. We describe the parallel evaluation of the segment dynamic program, which takes most of the inference time (Section 3.6). Layer $b$ is the table $D_b$ of Equation (8) after segment $b$. We evaluate layers sequentially because computing $D_b$ requires $D_{b-1}$. Within each layer, we use fork–join parallelism: parallel for loops distribute the work, and a barrier at the end of the layer separates it from the next layer (Figure A3).

*Transition rows (parallel for loop).* Transitions out of the at most $K$ retained states are grouped into rows by incoming frontier and outgoing cumulative cost. A retained state $(r', z', \eta')$ enters rows with costs $r'$, $r' + 1$ and $r' + 2$, up to $R$. For an extension to index pair $z$, the outgoing cost is $r = r' + c(z', z)$, where $c(z', z) \in \{0, 1, 2\}$. For row grouping, we restrict each incoming frontier $\eta'$ to the targets needed after segment $b$. States with equal restricted frontiers and equal outgoing costs share a row. Equality is checked by hashing and confirmed by comparing all entries of the restricted maps. Factors in $\mathcal{F}_b$ are still scored from the full incoming state. Grouping by restricted frontier and cost gives at most $3K$ rows of $m^2$ destination index pairs. A persistent thread pool evaluates the rows in a parallel for loop with dynamic scheduling: threads claim rows one at a time through an atomic counter. Each task reads the previous layer, which is read-only, and writes scores and predecessors only to its own row buffer, so the writes are free of data races without locks. The join at the end of the loop, implemented with an atomic completion counter, is the barrier between layers. Factor values are precomputed once per layer as lookup tables. Let $\mathcal{F}_b^{\mathrm{res}} \subseteq \mathcal{F}_b$ contain the factors whose values depend on the incoming frontier. The rows of a layer take $O(Km^2(1 + |\mathcal{F}_b^{\mathrm{res}}|))$ work and $O(Km^2)$ space; the retained frontiers take $O(K|\eta|)$ bits, and traceback stores $O(BK)$ entries.

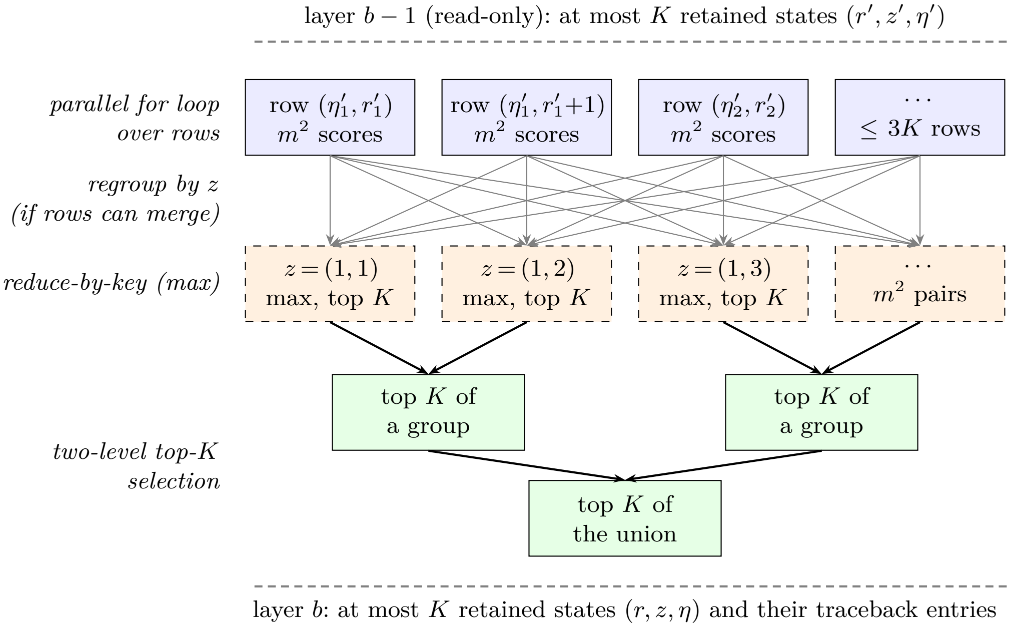

**Fig. A3:** Parallel evaluation of one layer of the segment dynamic program (Equation (8), Appendix C.5). Segments are indexed by $b = 1, \ldots, B$, and layer $b$ is the table $D_b$, whose states cover segments $1, \ldots, b$. A state $(r, z, \eta)$ records cumulative recombination cost $r$, excluding suffix exchanges. The index pair $z$ specifies the two reference haplotypes selected for segment $b$, with $m^2$ ordered pairs for $m$ reference haplotypes. The frontier $\eta$ records the target presence indicators needed by unscored factors. Layer $b-1$ has at most $K$ retained states $(r', z', \eta')$. Subscripts on $r'$ and $\eta'$ distinguish example preceding states. *Parallel for loop* (blue): each row is indexed by an incoming frontier $\eta'$, restricted to targets needed after segment $b$, and an outgoing cumulative cost $r = r' + c(z', z)$. Here $c(z', z)$ is the minimum number of reference-haplotype switches across the two inferred paths between consecutive segments, allowing a suffix exchange at no additional cost (Equation (7)). Since $c(z', z) \in \{0, 1, 2\}$, there are at most $3K$ rows. Each task computes the scores for all $m^2$ destination index pairs $z$ in one row. A second parallel for loop computes the completion bounds once per outgoing cost. *Regrouping* and *reduce-by-key* (orange, dashed): if the presence indicators for segment $b$ can make distinct incoming frontiers equal, each task reads the scores of one destination index pair $z$ from all rows, and equal states $(r, z, \eta)$ are merged, keeping the highest-ranked state; otherwise each row already holds distinct states. *Top-K selection* (green): each partition, defined by a row or a destination index pair, retains its $K$ highest-ranked distinct states, or all states if fewer than $K$ are available. Groups of partitions are reduced to their top $K$ in parallel, and a final selection keeps the top $K$ of the group results; ranking by score plus completion bound with deterministic tie-breaking gives the same result as serial selection. Barriers (dashed lines) synchronize tasks between consecutive DP layers; parallel tasks evaluate groups of states within each layer.

*Top-K selection (reduce-by-key and two-level selection).* We rank the distinct candidate states of layer $b$ by score plus completion bound (Section 2.3). A parallel for loop computes completion bounds once per outgoing cost. We break ties by score, predecessor, index pair and row, defining a strict total order. When updating the presence indicators in segment $b$ can make distinct incoming frontiers equal, we partition states by destination index pair $z$. Each task then reads the column of the row-by-pair score matrix for its $z$ in place. Otherwise, each row forms a partition. Within each partition, we merge equal states $(r, z, \eta)$ using reduce-by-key, keeping the highest-ranked state under the total order. We then use partial selection rather than a full sort to retain the $K$ highest-ranked distinct states, or all states if fewer than $K$ are available. Groups of 32 partitions are then reduced to their top $K$ in parallel, and a final selection keeps the top $K$ of the group results. A discarded state has at least $K$ distinct states ranked above it within the same partition or group. Under the fixed total order, it cannot belong to the global top $K$. The result therefore equals serial selection and is independent of the number of threads and task scheduling.

##### C.6 Checkpointed traceback

To recover the refined pair without storing predecessors for every run, the stage-1 refinement retains score layers at intervals of $J \in [|\mathcal{R}|]$ runs, starting at the first run. The saved layers $D_i^{\mathrm{rep}}$ are *checkpoints* (Appendix C.3), as in checkpointed sequence alignment [22]. The refinement recomputes one interval at a time with the same recurrence and tie-breaking order during traceback (Figure A4), giving the same pair as full traceback. For $R \leq 2(|\mathcal{R}| - 1)$, where the right-hand side is the largest possible cost over $|\mathcal{R}|$ runs, the refinement uses $O(|\mathcal{R}|(R+1)m^2)$ work. The checkpoint score layers, two working score layers and one interval's traceback predecessors require $O((\lceil |\mathcal{R}|/J \rceil + J)(R+1)m^2)$ space. With $J = \lceil \sqrt{|\mathcal{R}|} \rceil$, the space bound becomes $O(\sqrt{|\mathcal{R}|}(R+1)m^2)$.

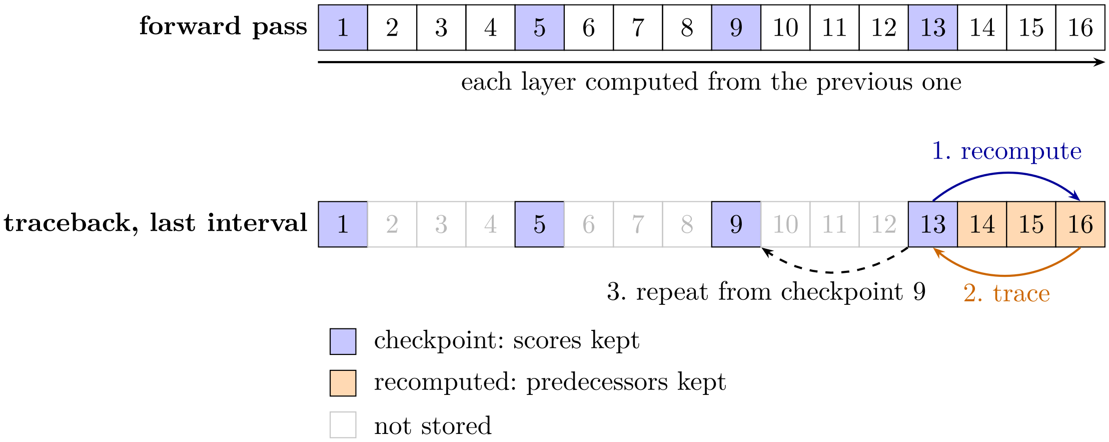

**Fig. A4:** Checkpointed traceback of the stage-1 constrained refinement (Appendices C.3 and C.6) for $|\mathcal{R}| = 16$ runs and checkpoint spacing $J = 4$. Layer $i$ contains $(R+1)m^2$ scores $D_i^{\mathrm{rep}}[r, z]$ for prefixes through run $i$. Here $r \in \{0, \ldots, R\}$ is the exact recombination cost and $z \in [m]^2$ is the final reference-haplotype index pair. Forward pass: we compute every layer but retain only score layers 1, 5, 9 and 13 as checkpoints, without predecessor pointers. Traceback: (1) we recompute layers 14–16 from checkpoint 13, storing their predecessors; (2) we follow the predecessor pointers from the selected state in layer 16 back to layer 13; (3) we recompute layers 10–13 from checkpoint 9 to recover the predecessors at layer 13 and continue traceback to layer 9. We repeat for the earlier intervals, retaining only one interval's predecessors at a time. The stored data comprise at most $\lceil |\mathcal{R}|/J \rceil$ checkpoint score layers, $J$ predecessor layers and two working score layers. Using the same recurrence and tie-breaking order recovers the same pair as retaining all predecessor layers. Every layer after the first is evaluated once more during traceback.

### D Evidence and calibration

We estimate coverage weights from short-read counts and linkage weights from read pairs and the reference panel. Here we give the models, calibration procedures and numerical representations used in the two stages of Section 2.4.

#### D.1 Count and phase models

**Calibration.** To derive coverage weights from read counts, we first estimate the read-count distribution using conserved strings. A string has a *unique locus* if it occurs at most once on each reference haplotype, always at the same graph position. Let $\mathcal{C} \neq \emptyset$ be the set of strings with a unique locus that occur on every reference haplotype, and let $Y_s \in \mathbb{N}$ be the number of short reads containing string $s$ or its reverse complement. We compute the mean $\widehat{\mu}$ and variance $\widehat{\mathrm{Var}}$ of the counts $Y_s$ over $\mathcal{C}$, including zeros. We assume $\widehat{\mu} > 0$. The conserved strings in $\mathcal{C}$ serve as *calibration controls*; we assume they occur once on each sample haplotype. For finite $\zeta > 0$, let $\mathrm{NB}(y; \mu, \zeta)$, $y \in \mathbb{N}$, be the negative binomial probability mass function with mean $\mu$ and variance $\mu + \mu^2/\zeta$ [53]. At $\zeta = \infty$, we use its Poisson limit with mean $\mu$. The base count distribution has mean $\widehat{\mu}/2$ for one copy and $i\widehat{\mu}/2$ for $i$ copies, before zero inflation. If $\widehat{\mathrm{Var}} > \widehat{\mu}$, we set $\widehat{\zeta} = \widehat{\mu}^2/(\widehat{\mathrm{Var}} - \widehat{\mu})$; otherwise we set $\widehat{\zeta} = \infty$. Let $\widehat{p}_{\mathcal{C}}$ be the fraction of zero counts in $\mathcal{C}$. We set the zero-inflation probability to $p_{\mathrm{drop}} = \max\{0,\, 1 - (1 - \widehat{p}_{\mathcal{C}})/(1 - \mathrm{NB}(0; \widehat{\mu}, \widehat{\zeta}))\}$ if $\mathrm{NB}(0; \widehat{\mu}, \widehat{\zeta}) < 1$, and to $p_{\mathrm{drop}} = 0$ otherwise, since the base distribution is then concentrated at zero [34].

**Single-locus targets.** For a target whose string has a unique locus in one segment, we estimate the posterior probabilities of presence on zero, one or both inferred haplotypes. Let $p_{\varnothing} \in [0, 1]$ be the probability of a zero read count for an absent target. We write $\mathrm{Poi}^+(y; \mu_0)$ for the probability mass function of a zero-truncated Poisson distribution with parameter $0 \leq \mu_0 \leq \widehat{\mu}/2$, using the limiting distribution $\mathrm{Poi}^+(y; 0) = [y = 1]$ at $\mu_0 = 0$. We model the read count of an absent target by $\psi_0(y) = p_{\varnothing}[y = 0] + (1 - p_{\varnothing})\,\mathrm{Poi}^+(y; \mu_0)$. For a target present in $i \geq 1$ copies, we use $\psi_i(y) = p_{\mathrm{drop}}[y = 0] + (1 - p_{\mathrm{drop}})\,\mathrm{NB}(y; i\widehat{\mu}/2, \widehat{\zeta})$. Let $p^{\mathrm{prior}}$ be the prior distribution on $d \in \{0, 1, 2\}$. We fit the prior and the parameters $p_{\varnothing}$ and $\mu_0$ by expectation maximization using all single-locus targets, including targets with zero counts. We convert the posteriors $p_s(d)$ to coverage weights using Equation (9). When both read types are supplied, we use only short-read counts in the count likelihoods and obtain linked observations from both. If only Hi-C reads are supplied, Hi-C counts replace short-read counts in the count likelihoods, copy levels and marker selection; all reported runs include short reads.

**Repeated targets.** For repeated targets, the read-count model depends on the total number of copies across the two inferred haplotypes. In contrast, $d_s$ counts the inferred haplotypes on which the target's occurrence threshold is met. For a repeated string confined to one segment and represented by a single target $s$ with $\theta_s = 1$, let $p^{\mathrm{mix}}_{s,d}(i) \in [0, 1]$ be the probability of $i \in \mathbb{N}$ total copies in two reference haplotypes, conditional on exactly $d \in \{1, 2\}$ of the two haplotypes containing the target string. If this event has positive probability, $\sum_{i \in \mathbb{N}} p^{\mathrm{mix}}_{s,d}(i) = 1$; otherwise, we set $p^{\mathrm{mix}}_{s,d}(i) = 0$ for all $i$. We assume independent uniform sampling with replacement before conditioning. We use equal priors on presence in one or both haplotypes, conditioned on presence: $p_s(0) = 0$ and

$$\psi_{s,d} = \sum_{i \geq 1} p^{\mathrm{mix}}_{s,d}(i)\,\mathrm{NB}(Y_s; i\widehat{\mu}/2, \widehat{\zeta}), \qquad (p_s(2), p_s(1)) = \frac{(\psi_{s,2}, \psi_{s,1})}{\psi_{s,1} + \psi_{s,2}}.$$

If the target string occurs on every reference haplotype, then $\psi_{s,1} = 0$ and $(p_s(0), p_s(1), p_s(2)) = (0, 0, 1)$.

**Copy levels.** An occurrence threshold of 1 records whether a string is present on a haplotype, but does not distinguish one copy from several. To distinguish copy numbers, we create targets at successive occurrence thresholds, called *copy levels*. We create copy levels only for strings confined to one segment, with a positive short-read count and maximum panel copy number from 2 to 64; other retained strings use targets of occurrence threshold 1. For such a string, let $m_i$ be the number of reference haplotypes on which it occurs exactly $i$ times, including $i = 0$. The family $\mathcal{S}$ contains one target $s^{(\ell)}$ per level $\ell = 1, \ldots, \max\{i : m_i > 0\}$, with the same string, occurrence threshold $\ell$ and its own weights and factors. For copy counts $(i, i')$ represented in the panel, the number of inferred haplotypes meeting occurrence threshold $\ell$ is $[i \geq \ell] + [i' \geq \ell] \in \{0, 1, 2\}$. Let $\tilde{Y}_s$ count all exact occurrences of the string or its reverse complement in the reads, counting each starting position once. In contrast, $Y_s$ is the number of reads containing the string or its reverse complement. We compute the posterior probabilities of presence on zero, one or both haplotypes using prior weights $m_i m_{i'}$ and likelihood $\psi_{i+i'}(\tilde{Y}_s)$. Since $\sum_\ell ([i \geq \ell] + [i' \geq \ell]) = i + i'$, the levels encode the total copy number. We use conserved single-locus strings as calibration controls rather than coverage targets. We retain zero-count strings only at a unique locus in one segment and exclude them from linkage markers (Appendix D.3).

**Panel preselection.** We preselect a subset of panel samples using read $k$-mer counts, as in `VG` haplotype sampling [61]. We initialize the selected panel with the designated reference haplotype (CHM13 in our experiments), then greedily add both haplotypes of each selected sample. Let $\mathcal{W}$ be the collection of fixed reference windows, each represented by its target set $\mathcal{S}'$. For each candidate sample, we evaluate the panel obtained by adding its two haplotypes. We take the minimum count-likelihood cost over haplotype pairs within each window and select the sample that minimizes the sum over windows. Let $\psi_s^{\mathrm{sel}}(d)$ be the likelihood of the observed count given presence on $d \in \{0, 1, 2\}$ haplotypes. For $d = 1, 2$, we use negative binomial count distributions with means $\widehat{\mu}_{\mathrm{sel}}/2$ and $\widehat{\mu}_{\mathrm{sel}}$, respectively. We fit the mean $\widehat{\mu}_{\mathrm{sel}} > 0$ and dispersion using strings that occur exactly once on every reference haplotype and have all occurrences in one reference window. Before fitting, we exclude strings whose counts exceed three times the larger of 1 and the median count over the candidate strings. For $d = 0$, we use a Poisson count distribution with mean $\max\{\frac{1}{2}, \widehat{\mu}_{\mathrm{sel}}/100\}$. Let $\chi_i(s)$ indicate presence on $H_i$, and let $c_{\max} \in \mathbb{N}_{>0}$ bound each target's contribution to the selection cost. We define the target cost by

$$c_s^{\mathrm{sel}}(d) = \min\left\{ c_{\max}, \left\lfloor 16 \left( \max_{d' \in \{0,1,2\}} \ln \psi_s^{\mathrm{sel}}(d') - \ln \psi_s^{\mathrm{sel}}(d) \right) + \tfrac{1}{2} \right\rfloor \right\}.$$

The selection criterion is

$$\sum_{\mathcal{S}' \in \mathcal{W}} \min_{i,i' \text{ retained}} \sum_{s \in \mathcal{S}'} c_s^{\mathrm{sel}}\big(\chi_i(s) + \chi_{i'}(s)\big).$$

We use selection targets that occur at most once on each reference haplotype, are absent from at least one reference haplotype, and have all occurrences mapped to a single reference window. We exclude targets with counts above the cutoff used to fit the count model. We preselect using only the reads and panel, without benchmark variants or their phase. Table A3 lists the parameter values.

**Panel phase factors.** The reference panel provides phase evidence between informative segments. A segment is *informative* if it contains an observed single-locus target present on some but not all reference haplotypes. We retain one target per distinct set of reference haplotypes on which it is present. For each informative segment $b$ that has a following informative segment, let $\mathcal{A}_b$ contain the pairs $\{s, s'\}$ with one retained target from $b$ and one from the next informative segment. For $\{s, s'\} \in \mathcal{A}_b$, let $m_{11}$, $m_{10}$, $m_{01}$ and $m_{00}$ count reference haplotypes with both targets present, only $s$ present, only $s'$ present, and neither target present, respectively. Let $M_{\mathrm{cis}} = m_{11} m_{00}$ and $M_{\mathrm{trans}} = m_{10} m_{01}$ be the unnormalized weights of the cis and trans configurations, respectively, given that both targets are heterozygous. We create a panel factor $g$ exactly when $M_{\mathrm{cis}} \neq M_{\mathrm{trans}}$; then $M_{\mathrm{cis}} + M_{\mathrm{trans}} > 0$. We set $\tau_g = \mathrm{sgn}(M_{\mathrm{cis}} - M_{\mathrm{trans}})$, the sign of the targets' linkage disequilibrium [35]. We assign the factor weight $\omega_g^{\mathrm{pre}} = t_s t_{s'} |M_{\mathrm{cis}} - M_{\mathrm{trans}}| / (|\mathcal{A}_b| (M_{\mathrm{cis}} + M_{\mathrm{trans}}))$ before confidence scaling, so each pair of consecutive informative segments contributes at most one unit of weight. We keep panel and read factors on the same target pair as separate elements of $\mathcal{E}$.

**Linkage calibration and phase support.** Linkage reliability depends on the evidence source and, for read pairs, the separation of their mapped ends. We adapt the distance-dependent Hi-C error calibration of `HapCUT2` and `hifiasm`, which estimate h-trans error rates (the fractions of read pairs joining different haplotypes) from the inferred phase [9, 16]. `HapCUT2` incorporates the estimated h-trans error rates into its fragment likelihood; `hifiasm` uses log-odds weights for pairwise phase links.

For the FDPI objective, we define classes by source, input read set, read support and distance, with a separate class for the panel (Appendix D.4). We estimate class confidences from $P^{\mathrm{rd}}$, the stage-1 pair $\widehat{P}$

reoriented using only read factors (Appendix C.4). Calibrating against $\widehat{P}$ itself can overstate panel reliability because the panel relations helped choose its orientation.

We distribute each read observation's weight equally among its pairs of observed single-locus targets in stage 1 and in proportion to $t_s t_{s'}$ in stage 2. Before confidence scaling, the weight $\omega_g^{\mathrm{pre}}$ is $t_s t_{s'} \alpha_f(\{s, s'\})$ for a read factor ($\kappa_f = 1$) and the panel weight for a panel factor. For a class $\gamma$ of factors, with target orientations evaluated on $P^{\mathrm{rd}}$, $W_\gamma^+ = \sum_{g \in \gamma} \omega_g^{\mathrm{pre}} [\tau_g \delta_{s_g} \delta_{s'_g} > 0]$ and $W_\gamma^- = \sum_{g \in \gamma} \omega_g^{\mathrm{pre}} [\tau_g \delta_{s_g} \delta_{s'_g} < 0]$ are the weights of factors with two heterozygous targets that $P^{\mathrm{rd}}$ satisfies and violates, respectively; factors with a homozygous or absent endpoint enter neither. With a pseudocount $\beta_0 \in \mathbb{Q}_{>0}$,

$$\widehat{p}_\gamma^{\mathrm{err}} = \frac{W_\gamma^- + \beta_0}{W_\gamma^+ + W_\gamma^- + 2\beta_0}, \qquad L_\gamma = \max\left\{0,\ \ln \frac{1 - \widehat{p}_\gamma^{\mathrm{err}}}{\widehat{p}_\gamma^{\mathrm{err}}}\right\}. \tag{A4}$$

We set the class confidence to $\kappa_\gamma = L_\gamma / \max_{\gamma'} L_{\gamma'} \in [0, 1]$ (0 if every $L_{\gamma'} = 0$) and round it to a rational value in $[0, 1]$ (Appendix D.4). Thus $\kappa_f = \kappa_\gamma$ for an observation $f$ of class $\gamma$. A class with $W_\gamma^- \geq W_\gamma^+$ has $L_\gamma = \kappa_\gamma = 0$, so its factors have zero final weight. As $P^{\mathrm{rd}}$ is inferred, $\widehat{p}_\gamma^{\mathrm{err}}$ measures consistency, not the true error rate.

We include the panel class in $\max_{\gamma'} L_{\gamma'}$ and assign zero confidence to empty classes. We set $\omega_g = \kappa_\gamma \omega_g^{\mathrm{pre}}$ before pooling factors with equal endpoints and relation. Stage-2 exchanges preserve the reference-haplotype pair selected in each segment and the coverage score $\mathrm{obj}_{\mathrm{cov}}(\widehat{P})$, but can change the number of inferred haplotypes on which a target is present. For example, suppose a target string occurs only on $P_1$, in two segments. Exchanging the subpaths of $P_1$ and $P_2$ within one of the segments makes the target present on both paths. The segment-domain restrictions require $\theta_s = 1$ and $h_s = t_s$ for a target occurring in multiple segments, so its coverage contribution is unchanged.

*Reported phase sets.* After path inference, we use linkage support to group heterozygous variant calls derived from the inferred haplotype sequences into phase sets. `HapCUT2` prunes variants with low posterior confidence and can split blocks at weakly supported linkages [16]. We likewise use local support to define phase sets, together with an estimate of local copy number. We assign calibration controls to 25 kb reference windows using the reference start coordinate of their segment (Table A3). For each window with at least 20 controls, we divide twice its median control count by the larger of 1 and the median count over all controls. Rounding the result to the nearest integer gives the estimated copy number. We treat windows with fewer than 20 controls as diploid.

For a heterozygous call $e$, let $\mathcal{T}_e$ be the targets covering its alleles. Let $\mathcal{I}_e$ contain triples $(s, s', g)$ where $s \in \mathcal{T}_e$ and factor $g$ connects $s$ and $s'$. We include a triple only when its two targets are confined to different segments. The current value of $\omega_g \phi_g$ minus its value after exchanging the subpaths in the segment containing $s$ is $\omega_g \tau_g \delta_s \delta_{s'}$, which the objective scales by $\lambda T / W$ when $W > 0$. We define the *phase support* of call $e$ by

$$\varDelta_e^{\mathrm{ph}} = \max_{\gamma'} L_{\gamma'} \sum_{(s, s', g) \in \mathcal{I}_e} \omega_g \tau_g \, \delta_s(P) \delta_{s'}(P), \tag{A5}$$

where the sum is 0 if $\mathcal{I}_e = \emptyset$. Since $\omega_g = \kappa_\gamma \omega_g^{\mathrm{pre}}$, $\varDelta_e^{\mathrm{ph}}$ is a weighted sum of signed class log odds $L_\gamma$, up to the rounding of $\kappa_\gamma$ (Appendix D.4). Thus $\varDelta_e^{\mathrm{ph}}$ is in nats. It is a conditional score, not a calibrated probability, because observations contribute correlated target pairs.

We first consider segments containing a heterozygous target confined to the segment. We assign a separate phase set to a segment if no phase factor connects its confined heterozygous targets to confined heterozygous targets in another segment. The same rule applies if its window has inferred copy number other than two. In the remaining segments, a call $e$ shares a phase set with other calls only if its phase support $\varDelta_e^{\mathrm{ph}}$ reaches a threshold $\theta_{\mathrm{phase}} \in \mathbb{R}_{>0}$ (Table A3). Otherwise, it receives its own phase set while retaining its orientation in the inferred haplotype pair. Phase-set assignment leaves the inferred haplotype sequences unchanged.

#### D.2 Linked-presence factor

We list the values of the linked-presence factor $\phi_g(P)$ from Equation (4) in Table A2.

**Table A2:** Values of the linked-presence factor $\phi_g(P)$ (Equation (4)) for cis ($\tau_g = 1$) and trans ($\tau_g = -1$) relations between targets $s_g$ and $s'_g$. Presence means that the target's occurrence count on a path is at least its threshold $\theta_s$. Homozygous and heterozygous denote presence on both paths and exactly one path, respectively.

| Presence of $s_g$ and $s'_g$ on the two paths | **Cis** ($\tau_g = 1$) | **Trans** ($\tau_g = -1$) |
| --- | --- | --- |
| both homozygous | 1 | 1 |
| one homozygous, one heterozygous | 1 | 1 |
| both heterozygous, on the same path | 1 | 0 |
| both heterozygous, on different paths | 0 | 1 |
| at least one target absent | 0 | 0 |

#### D.3 Linked observations

To obtain linkage evidence from read pairs, we first map both read ends to the selected reference haplotypes. We use an internal mapper adapted from the Hi-C read mapping in `hifiasm` [9]. We extend exact minimizer seeds along the reference haplotypes [55]. Each candidate mapping identifies a reference-haplotype interval supported by exact matches to the read end. Mapping support is the number of distinct read bases covered by exact matches. The read span extends from the first to the last matched base. For a Hi-C read end spanning a ligation junction, we select the candidate whose matched region starts closest to the read's $5'$ end. The candidate must have at least 60 exactly matching bases. We reject the candidate if an alternative mapping covers at least half of the candidate's read span and has at least 80% of the candidate's support. We retain a pair only if both ends map uniquely to the same graph component; if both ends of a short-read pair have reference positions, they must also lie on one contig at most 5 kb apart. We impose no distance limit on Hi-C pairs. For each retained pair, we form one linked observation (Section 2.1) between the *markers* of its two ends. We use target minimizers in the mapped part of each end that have a unique locus (Appendix D.1) and a positive short-read count as markers.

#### D.4 Fixed-point weights and linkage classes

*Fixed-point weights.* We use fixed-point arithmetic so that score comparisons and certificate evaluation are exact for the objective with rounded weights. We store all weights as integers, using a base scale of 1024. We round each coverage weight once to the nearest multiple of $1/1024$; since each is at most $\frac{1}{3}$ before rounding, the rounded weights of a target sum to at most $1023/1024 < 1$, and the coverage score of any pair changes by at most $|\mathcal{S}|/2048$. Linkage weights use two scales. We assign each retained linked observation with $\mathcal{A}_f \neq \emptyset$ 1024 weight units before confidence scaling and distribute them as in Appendix D.1. We pool contributions with the same linkage class and target pair, then multiply each pooled weight by $t_s t_{s'}$ and round down to an integer. Let $\widehat{\omega}_g^{\text{pre}}$ denote the resulting stored integer for a pooled factor $g$. Its weight before class-confidence scaling is $\widehat{\omega}_g^{\text{pre}}/1024$. We store the class confidence as $\widehat{\kappa}_\gamma = \text{round}(1024\,\kappa_\gamma)$ and the factor weight as $\widehat{\omega}_g^{\text{pre}}\widehat{\kappa}_\gamma$, in units of $1/1024^2$ observation. The common scale of the phase weights cancels in $\overline{C}(P)$.

*Linkage classes.* To calibrate observations with similar support, we group read observations by source (short reads or Hi-C), input read set (the read pairs supplied together), read support and the separation of the reference positions of their two ends. We classify support as full if both ends match exactly over their entire length and partial otherwise. Separation bins have limits 300, $10^3$, $3 \cdot 10^3$, $10^4$, $3 \cdot 10^4$, $10^5$, $3 \cdot 10^5$, $10^6$ and $3 \cdot 10^6$ bases. Unknown and inter-contig separations form separate classes. Panel relations form a separate class. The pseudocount $\beta_0$ in Equation (A4) is half of one observation before confidence scaling, that is, 512 stored weight units.

#### D.5 Expected number of recombinations

We follow Chandra et al. [6] and choose the recombination bound $R$ using the expected number of switches between reference haplotypes under the Li and Stephens model [39]. Let $\mathsf{L} \in \mathbb{N}_{>0}$ be the reference length in base pairs, $N_e \in \mathbb{R}_{>0}$ the effective population size and $\mathsf{r} \in (0, 1)$ the constant recombination rate per base pair. For a panel of $m$ reference haplotypes and adjacent sites one base pair apart, the expected number of switches per inferred haplotype is

$$\bar{r} = (\mathsf{L} - 1)\frac{m-1}{m}\left(1 - \exp\left(-\frac{4N_e\mathsf{r}}{m}\right)\right).$$

*Parameter values used in experiments.* We set $\mathsf{L} = 248{,}387{,}328$ bp to the length of chromosome 1 in CHM13 v2.0 [46]. The preselected panel has $m = 51$ reference haplotypes (25 diploid samples and the reference). We set $N_e = 5 \times 10^3$, within the reported range of 622 to 10,437 for current human populations [49]. We use $\mathsf{r} = 1.12 \times 10^{-8}$ Morgans/bp (1.12 cM/Mb), the recombination rate of human chromosome 1 [29]. The parameter values give $\bar{r} \approx 1069.6$. We set the diploid recombination bound to $R = 2\lfloor \bar{r} + \frac{1}{2} \rfloor = 2140$ and keep it fixed across all sequencing depths. The bound is based on an expected value; it does not guarantee that the true pair is feasible.

**Table A3:** Parameters of `DipGenie` v2, the same at every depth, with and without Hi-C. The phase threshold $\theta_{\text{phase}} = 3 \ln 10$, chosen empirically, applies to the phase-support score $\Delta_e^{\text{ph}}$ (Equation (A5)). The `VG + HapCUT2` and `PanGenie + HapCUT2` pipelines run `HapCUT2` with its default pruning threshold: a posterior probability of 0.8, equivalent to log odds $\ln 4 \approx 1.4$.

| Parameter | Value | Defined in |
| --- | --- | --- |
| $k$-mer length $k$ and window size $w$ | 31 bp, 25 $k$-mers | Section 3.1 |
| Linkage-score weight $\lambda$ | 1 | Problem 1 |
| Recombination bound $R$ | 2140 | Appendix D.5 |
| Beam width $K$ (maximum states per segment) | 512 | Section 2.3 |
| Preselected panel | 25 diploid samples<br>and one reference haplotype | Appendix D.1 |
| Selection windows, cost units per nat, $c_{\max}$ | 25 kb, 16, 255 | Appendix D.1 |
| Log-odds clipping threshold $\theta_{\text{clip}}$ | $3 \ln 10$ | Section 2.4 |
| Phase threshold $\theta_{\text{phase}}$ | $3 \ln 10 \approx 6.91$ nats | Appendix D.1 |
| Calibration pseudocount $\beta_0$ | $\frac{1}{2}$ observation (512 stored units) | Appendix D.4 |
| Copy-number windows | 25 kb; fewer than 20 controls: diploid | Appendix D.1 |
| Fixed-point scale | 1024 | Appendix D.4 |
| Separation bins of linkage classes | 300 bp to 3 Mb, 10 bins | Appendix D.4 |

### E Datasets

The chromosome 1 evaluation uses a reference panel that excludes HG002, nested subsets of HG002 reads, and truth datasets for variant calling and phasing.

*Pangenome panel.* We use the phased HPRC release 2 panel VCF prepared for `PanGenie` (`https://s3-us-west-2.amazonaws.com/human-pangenomics/pangenomes/scratch/2026_03_30_pangenie/mc_filtered_ids.vcf.gz`) [15]. It is derived from the VCF that `Minigraph-Cactus` produces for the HPRC release 2 graph on CHM13 v2.0 (GenBank GCA_009914755.4) [27, 44, 46]. The panel VCF contains 231 samples: 229 of the 230 samples assembled for release 2 (HG00272 is excluded from the graph), the external diploid assembly HG06807, and HG002. The HG002 haplotypes come from the HG002 Q100 v1.1 assembly (GenBank GCA_018852605.3 and GCA_018852615.3) [25]. Since HG002 Q100 provides our phasing truth, we remove HG002. We retain chromosome 1 and recompute allele counts. We then remove ALT alleles absent from all remaining haplotypes and remove VCF records without an ALT allele. The filtered panel contains 230 samples and 2,899,869 records (Table A4). Including the reference haplotype, the panel contains 461 haplotypes. We use the panel without HG002 for all three methods in every run.

**Table A4:** Chromosome 1 panel after removing HG002 (230 samples, 2,899,869 records, 198,357 of them multi-allelic), derived from the HPRC release 2 panel on CHM13 v2.0 [44, 46]. We report counts per ALT allele after splitting multi-allelic records with `bcftools norm -m -any` [11]. SNPs have single-base REF and ALT alleles; the remaining classes use the absolute length difference $\big||\text{ALT}| - |\text{REF}|\big|$ in bases. Het and Hom-ALT count the sample genotypes containing the ALT allele on exactly one haplotype or on both haplotypes, respectively, summed over the 230 samples; we report the mean per sample in the last two columns. MNP denotes a multi-nucleotide polymorphism.

| Class | ALT alleles | Het | Hom-ALT | Het/sample | Hom-ALT/sample |
|---|---:|---:|---:|---:|---:|
| SNP | 2,475,744 | 40,005,471 | 21,642,800 | 173,937 | 94,099 |
| MNP/complex (difference 0) | 217,685 | 3,342,370 | 1,538,893 | 14,532 | 6,691 |
| Indel (difference 1–49) | 815,296 | 14,584,459 | 5,527,283 | 63,411 | 24,032 |
| SV (difference $\geq 50$) | 73,313 | 326,539 | 74,917 | 1,420 | 326 |
| Total | 3,582,038 | 58,258,839 | 28,783,893 | 253,299 | 125,147 |

*Reads.* We use HG002 Illumina paired-end reads sequenced on NovaSeq for GIAB (SRA: SRR11321732) and Hi-C reads (Table A5) [28]. We align both read types to the complete CHM13 v2.0 reference [46]. We retain a pair if both mates align to chromosome 1. We remove duplicate Hi-C pairs with `pairtools` v1.1.2 before subsampling [48]. To vary depth, we order the retained short-read pairs and Hi-C pairs separately by a fixed-seed hash of their identifiers. For each depth of $2\times$, $4\times$, $8\times$, $16\times$ and $32\times$, we take read pairs from the beginning of each ordered list until the aligned coverage reaches the specified depth. For the Total condition, we use all chromosome-1 read pairs. For runs with Hi-C, we combine the short-read and Hi-C sets with the same depth label.

**Table A5:** HG002 read sets on chromosome 1: Illumina paired-end reads (SRA: SRR11321732) and Hi-C reads [28]. We align both read types to CHM13 v2.0 with `BWA-MEM2` v2.2.1 and use `samtools` to select pairs with both mates aligned to chromosome 1 [11, 46, 63]. We report aligned bases in the Bases columns and compute coverage by dividing by the chromosome length (248,387,328 bp). We construct nested read sets, so each smaller set is contained in every larger set.

| | Short reads | | | Hi-C | | |
|---|---|---|---|---|---|---|
| Depth | Pairs | Bases (Gb) | Coverage | Pairs | Bases (Gb) | Coverage |
| 2× | 1,010,427 | 0.50 | 2.00× | 1,041,537 | 0.50 | 2.00× |
| 4× | 2,020,746 | 0.99 | 4.00× | 2,083,312 | 0.99 | 4.00× |
| 8× | 4,041,326 | 1.99 | 8.00× | 4,166,138 | 1.99 | 8.00× |
| 16× | 8,082,865 | 3.97 | 16.00× | 8,332,478 | 3.97 | 16.00× |
| 32× | 16,166,086 | 7.95 | 32.00× | 16,664,447 | 7.95 | 32.00× |
| Total | 29,634,294 | 14.57 | 58.66× | 29,259,699 | 13.96 | 56.19× |

Note: The short reads are $2 \times 250$ bp (Illumina NovaSeq 6000). The Hi-C reads ($2 \times 251$ bp) are the HPRC HG002 files `https://s3-us-west-2.amazonaws.com/human-pangenomics/NHGRI_UCSC_panel/HG002/hpp_HG002_NA24385_son_v1/hic/HG002.HiC_2_NovaSeq_rep1_run2_S1_L001_R1_001.fastq.gz` and `https://s3-us-west-2.amazonaws.com/human-pangenomics/NHGRI_UCSC_panel/HG002/hpp_HG002_NA24385_son_v1/hic/HG002.HiC_2_NovaSeq_rep1_run2_S1_L001_R2_001.fastq.gz`.

*Truth.* We use the GIAB v5.0q HG002 small-variant and structural-variant benchmarks on CHM13 v2.0 (`https://ftp-trace.ncbi.nlm.nih.gov/ReferenceSamples/giab/release/AshkenazimTrio/HG002_NA24385_son/v5.0q/`) [46, 47]. We restrict the small-variant and SV truth VCFs and their respective benchmark BED files to chromosome 1. We use the same truth files and evaluation regions for all methods.

To summarize the SNP sites in the small-variant benchmark regions, we left-align variants against CHM13 v2.0 and split multi-allelic records with `bcftools norm` before selecting SNPs [11]. Counting each position once gives 256,457 SNP sites, of which 171,740 are heterozygous. For SNP accuracy, we compare each method's calls with the truth using `hap.py` and its `vcfeval` engine [10, 33]. The default query preprocessing left-shifts variants and decomposes complex calls into SNPs and indels. We exclude query records with any allele longer than 10 kb from SNP evaluation only. We report the `PASS` SNP summary, whose `TRUTH.TOTAL` count ranges from 256,050 to 256,079 across comparisons.

We evaluate SVs of at least 50 bp within the SV benchmark regions using `Truvari bench` followed by `Truvari refine` with `MAFFT` [19, 20, 31]. We remove records containing an `ALT=*` allele from both the truth and query VCFs. We retain SNPs and indels in the input VCFs to provide sequence context for refinement. The refined variant-level summaries contain 1,607 truth SVs. The evaluation commands and software versions are given in Table A6.

*Reproducibility.* We provide scripts to download the data and reproduce all results of Section 3 at `https://github.com/gsc74/DipGenie/tree/master/data/expts/Chromosome_1`.

### F Supplementary tables

We provide the commands, resource measurements and diagnostic analyses supporting Section 3 in the following tables.

- Table A6: commands and versions of every method and of the evaluation (Section 3.2).
- Tables A7 and A8: processing time and peak memory with and without Hi-C (Section 3.6).
- Tables A9 and A10: SNP and SV errors with and without Hi-C (Sections 3.4 and 3.5).
- Table A11: switch and Hamming error rates after truth-guided rephasing (Section 3.4).
- Table A12: Hi-C linkage evidence and recombination counts (Sections 3.4 and 3.7).

**Table A6:** Commands for the evaluated pipelines and accuracy assessment. We number the commands in execution order. Complete preparation and conversion steps are in the reproduction scripts (Appendix E). `DipGenie` v2 runs steps 1–2; `VG + HapCUT2` runs 3–13 and then 16–23; `PanGenie + HapCUT2` runs 14–15 and then 16–23; every call set is evaluated with 24–29. File names are placeholders: `chm13.fa` denotes the complete CHM13 v2.0 reference, and `chr1.fa` and `chm13.chr1.fa` denote its chromosome 1 sequence [46]. An empty Tool cell repeats the tool above, and wrapped lines are indented. `HTSbox` and `yak` are available at `https://github.com/lh3/htsbox` and `https://github.com/lh3/yak`. Each run uses 64 cores (Section 3.1).

| Step | Tool | Command |
|---|---|---|
| `DipGenie` *v2: index construction and inference* | | |
| 1 | `DipGenie` v2 | `DipGenie --vcf panel.vcf.gz --reference chr1.fa --write-index chr1.gindex -t 64` |
| 2 | | `DipGenie --gindex chr1.gindex --out out -t 64 -R 2140 --sample HG002 --output-vcf calls.vcf.gz --sr -r1 sr.R1.fq.gz -r2 sr.R2.fq.gz --hic -h1 hic.R1.fq.gz -h2 hic.R2.fq.gz`<br>With `--output-vcf`, step 2 calls variants from the two haplotypes with the `dipcall` stages of step 13 in process. Short-read-only runs omit the Hi-C options `--hic -h1 hic.R1.fq.gz -h2 hic.R2.fq.gz`. |
| `VG + HapCUT2`*: haplotype sampling and variant calling (then steps 16–23)* | | |
| 3 | `VG` v1.78.0 [61] | `vg construct -v panel.vcf.gz -r chr1.fa -aS -f -i -p > panel.vg; vg convert -x panel.vg > panel.xg` |
| 4 | | `vg gbwt -x panel.xg -v panel.vcf.gz --num-jobs 64 -o haplotypes.gbwt` |
| 5 | | `vg gbwt -x panel.xg -E -o reference.gbwt; vg gbwt -m haplotypes.gbwt reference.gbwt -o panel.gbwt` |
| 6 | | `vg gbwt -x panel.xg panel.gbwt -g panel.gbz` |
| 7 | | `vg index -t 64 --no-nested-distance -j panel.dist panel.gbz` |
| 8 | | `vg gbwt --num-threads 64 -r panel.ri -Z panel.gbz` |
| 9 | | `vg haplotypes -v2 -t 64 -d panel.dist -H panel.hapl panel.gbz` |
| 10 | `KMC` v3.2.4 [32] | `kmc -k29 -m16 -okff -t64 -hp @reads.list sample tmp_dir` |
| 11 | `VG` v1.78.0 | `vg haplotypes --diploid-sampling -v2 -t 64 -i panel.hapl -k sample.kff -g sample.gbz panel.gbz` |
| 12 | | `vg paths -x sample.gbz -F -S recombination > haplotypes.fa` |
| 13 | `dipcall` v0.3 [37]<br>`minimap2` v2.31 [36],<br>`HTSbox` r352 | `call_fasta haplotypes.fa chr1.fa calls.vcf.gz`<br>`call_fasta` runs the stages of `run-dipcall` in process: `minimap2` alignment with preset `asm5`, `htsbox pileup -q5 -evcf` and the `dipcall` filters; it is the caller of step 2. |

Continued on the next page

Table A6 (continued)

| Step | Tool | Command |
|---|---|---|
| `PanGenie + HapCUT2`*: genotyping (then steps 16–23)* | | |
| 14 | `PanGenie` v4.2.2 [15] | `PanGenie-index -r chr1.fa -v panel.vcf -t 64 -e 3000000000 -o index` |
| 15 | | `zcat sr.R1.fq.gz sr.R2.fq.gz > sr.fq; PanGenie -f index -i sr.fq -s HG002 -j 64 -t 64 -e 3000000000 -o pangenie` |
| `HapCUT2` *phasing of the* `VG` *and* `PanGenie` *calls* | | |
| 16 | `bcftools` v1.25 [11] | `bcftools norm -f chm13.fa -m -any calls.vcf \| bcftools view -i 'GT="alt"' \| bcftools sort -o calls.norm.vcf` |
| 17 | `BWA-MEM2` v2.3 [63], `samtools` v1.25 [11] | `bwa-mem2 mem -5SPM -t 64 chm13.fa hic.R1.fq.gz hic.R2.fq.gz \| samtools fixmate -m -@8 - - \| samtools sort -@32 -m 2G -o hic.sorted.bam -` |
| 18 | | `bwa-mem2 mem -R '@RG\tID:HG002\tSM:HG002' -t 64 chm13.fa sr.R1.fq.gz sr.R2.fq.gz \| samtools fixmate -m -@8 - - \| samtools sort -@32 -m 2G -o sr.sorted.bam -` |
| 19 | `samtools` v1.25 | `samtools markdup -@16 hic.sorted.bam hic.md.bam; samtools view -b -o hic.bam hic.md.bam chr1` (likewise `sr.bam`) |
| 20 | `HapCUT2` v1.3.4 [16] | `extractHAIRS --hic 1 --indels 1 --ref chm13.fa --bam hic.bam --VCF calls.norm.vcf --out hic.frag` |
| 21 | | `extractHAIRS --nf 1 --indels 1 --ref chm13.fa --bam sr.bam --VCF calls.norm.vcf --out sr.frag` |
| 22 | | `cat sr.frag hic.frag > all.frag` |
| 23 | | `HAPCUT2 --hic 1 --fragments all.frag --VCF calls.norm.vcf --output hap --outvcf 1`<br>Short-read-only runs skip steps 17, 20 and 22, run step 21 without `--nf 1`, and run step 23 with `--fragments sr.frag` and without `--hic 1`. |
| *Evaluation of every call set* | | |
| 24 | `hap.py` v0.3.15 [33], `RTG Tools` v3.13 [10] | `hap.py truth.vcf.gz query.vcf.gz -r chm13.fa -f truth.bed -o happy --engine vcfeval --engine-vcfeval-template chm13.sdf --gender male --threads 64`<br>For step 24, query records with any allele longer than 10 kb are excluded; steps 25–26 have no such length filter. |
| 25 | `Truvari` v5.5.0 [19] | `truvari bench -b truth.vcf.gz -c query.vcf.gz -f chm13.fa -o bench_dir --includebed sv.bed --pick ac --passonly -r 2000 -C 5000` |
| 26 | `Truvari` v5.5.0 [20], `MAFFT` v7.526 [31] | `truvari refine --align mafft --use-original-vcfs --threads 64 bench_dir` |
| 27 | `yak` r93 | `yak count -t 64 -o mat.yak chr1_MATERNAL.fa; yak count -t 64 -o pat.yak chr1_PATERNAL.fa` |
| 28 | `bcftools` v1.25 | `bcftools consensus -s HG002 -H 1 --mask outside.bed -f chm13.chr1.fa calls.vcf.gz > hap1.fa` (likewise `-H 2`) |
| 29 | `yak` r93 | `yak trioeval -c1 -d1 -t 64 pat.yak mat.yak hap1+hap2.fa` |

**Table A7:** Processing time (hours:minutes:seconds) and peak resident set size (RSS) for HG002 chromosome 1 with short reads and Hi-C on 64 cores. We split the processing time into stages. For `DipGenie` v2, the Inference/genotyping column covers read processing, genotyping and phasing, and the Joint DP column shows the part of this time spent in the joint dynamic program (Section 2.3). For the pipelines, the Inference/genotyping column covers $k$-mer counting and haplotype sampling (`VG`) or genotyping (`PanGenie`), and the Phasing column covers read alignment, fragment extraction and `HapCUT2`. The Calling column covers `dipcall` (`DipGenie` v2 and `VG`), and the Load/other column covers the rest of the `DipGenie` v2 process, mainly graph loading. We obtain the Total column by summing the timed stages before rounding to seconds. Depth applies separately to short reads and Hi-C; for the Total row, we use 58.7× short reads and 56.2× Hi-C. We report the maximum RSS across the reported stages in the RSS column. We measure total time and RSS with GNU `time` and use internal timers for `DipGenie` inference and calling. We exclude index construction and evaluation, together with untimed pipeline steps (VCF normalization, duplicate marking and file conversion).

| Depth | Method | Inference/<br>genotyping | Joint<br>DP | Phasing | Calling | Load/<br>other | Total | RSS<br>(GiB) |
|---|---|---:|---:|---:|---:|---:|---:|---:|
| | `VG + HapCUT2` | 0:07:02 | – | 0:02:01 | 0:05:01 | – | 0:14:03 | 39.6 |
| 2× | `PanGenie + HapCUT2` | 0:08:21 | – | 0:01:41 | – | – | 0:10:02 | 39.5 |
| | `DipGenie` v2 | 1:37:15 | 1:23:00 | – | 0:04:54 | 0:02:38 | 1:44:47 | 103.1 |
| | `VG + HapCUT2` | 0:07:16 | – | 0:02:47 | 0:04:53 | – | 0:14:55 | 48.8 |
| 4× | `PanGenie + HapCUT2` | 0:09:04 | – | 0:02:48 | – | – | 0:11:51 | 48.7 |
| | `DipGenie` v2 | 1:42:27 | 1:26:35 | – | 0:04:48 | 0:02:36 | 1:49:51 | 105.7 |
| | `VG + HapCUT2` | 0:07:10 | – | 0:05:32 | 0:04:48 | – | 0:17:31 | 61.7 |
| 8× | `PanGenie + HapCUT2` | 0:07:54 | – | 0:06:17 | – | – | 0:14:12 | 61.7 |
| | `DipGenie` v2 | 1:56:54 | 1:32:07 | – | 0:04:37 | 0:02:36 | 2:04:07 | 108.7 |
| | `VG + HapCUT2` | 0:07:15 | – | 0:09:06 | 0:04:48 | – | 0:21:10 | 85.8 |
| 16× | `PanGenie + HapCUT2` | 0:07:54 | – | 0:12:14 | – | – | 0:20:09 | 86.1 |
| | `DipGenie` v2 | 2:13:21 | 1:40:57 | – | 0:04:39 | 0:02:36 | 2:20:37 | 113.9 |
| | `VG + HapCUT2` | 0:07:25 | – | 0:20:04 | 0:04:40 | – | 0:32:10 | 131.5 |
| 32× | `PanGenie + HapCUT2` | 0:08:32 | – | 0:19:51 | – | – | 0:28:23 | 131.5 |
| | `DipGenie` v2 | 2:42:38 | 1:51:19 | – | 0:04:42 | 0:02:38 | 2:49:58 | 122.2 |
| | `VG + HapCUT2` | 0:07:44 | – | 0:31:40 | 0:04:40 | – | 0:44:03 | 136.4 |
| Total | `PanGenie + HapCUT2` | 0:08:49 | – | 0:34:09 | – | – | 0:42:58 | 136.0 |
| | `DipGenie` v2 | 3:26:13 | 2:12:23 | – | 0:04:49 | 0:02:37 | 3:33:39 | 130.8 |

**Table A8:** Processing time (hours:minutes:seconds) and peak resident set size (RSS) for HG002 chromosome 1 with short reads only on 64 cores. For the Total row, we use 58.7× short-read coverage. We use the column definitions of Table A7.

| Depth | Method | Inference/<br>genotyping | Joint<br>DP | Phasing | Calling | Load/<br>other | Total | RSS<br>(GiB) |
|---|---|---|---|---|---|---|---|---|
| 2× | `VG + HapCUT2` | 0:07:02 | – | 0:00:36 | 0:05:01 | – | 0:12:39 | 39.6 |
| | `PanGenie + HapCUT2` | 0:08:21 | – | 0:00:37 | – | – | 0:08:58 | 39.5 |
| | `DipGenie` v2 | 1:44:55 | 1:22:47 | – | 0:04:45 | 0:02:35 | 1:52:15 | 103.9 |
| 4× | `VG + HapCUT2` | 0:07:16 | – | 0:00:59 | 0:04:53 | – | 0:13:08 | 48.8 |
| | `PanGenie + HapCUT2` | 0:09:04 | – | 0:01:02 | – | – | 0:10:06 | 48.7 |
| | `DipGenie` v2 | 1:50:37 | 1:24:06 | – | 0:04:47 | 0:02:38 | 1:58:02 | 105.1 |
| 8× | `VG + HapCUT2` | 0:07:10 | – | 0:01:43 | 0:04:48 | – | 0:13:41 | 61.7 |
| | `PanGenie + HapCUT2` | 0:07:54 | – | 0:01:44 | – | – | 0:09:38 | 61.7 |
| | `DipGenie` v2 | 1:54:43 | 1:25:40 | – | 0:04:43 | 0:02:42 | 2:02:08 | 109.0 |
| 16× | `VG + HapCUT2` | 0:07:15 | – | 0:03:05 | 0:04:48 | – | 0:15:08 | 85.8 |
| | `PanGenie + HapCUT2` | 0:07:54 | – | 0:03:30 | – | – | 0:11:24 | 86.1 |
| | `DipGenie` v2 | 2:00:37 | 1:28:29 | – | 0:04:42 | 0:02:41 | 2:08:00 | 110.6 |
| 32× | `VG + HapCUT2` | 0:07:25 | – | 0:06:30 | 0:04:40 | – | 0:18:36 | 131.5 |
| | `PanGenie + HapCUT2` | 0:08:32 | – | 0:06:34 | – | – | 0:15:06 | 131.5 |
| | `DipGenie` v2 | 2:14:29 | 1:27:40 | – | 0:04:52 | 0:02:41 | 2:22:02 | 115.2 |
| Total | `VG + HapCUT2` | 0:07:44 | – | 0:11:38 | 0:04:40 | – | 0:24:01 | 136.4 |
| | `PanGenie + HapCUT2` | 0:08:49 | – | 0:11:41 | – | – | 0:20:30 | 136.0 |
| | `DipGenie` v2 | 2:40:24 | 1:32:57 | – | 0:04:47 | 0:02:42 | 2:47:52 | 122.0 |

**Table A9:** SNP and SV errors on HG002 chromosome 1 with short reads and Hi-C. We classify SNP false negatives (FN) and false positives (FP) by the `hap.py` match type of each record [33]. The categories are *missed* or *absent*, no matching record in the other call set; *nearby*, a non-matching record within 30 bp; *genotype*, the same allele with a different genotype. The three classes sum to FN and to FP. We count SNP true positives (TP) and FN on the truth side of the `hap.py` comparison, and SNP FP on the query side. We obtain SV FN and FP with `Truvari refine` [19, 20]. `Truvari` calls the benchmark the base set and the evaluated calls the comparison set: $\text{TP}_{\text{base}}$ is the number of benchmark SVs matched by a call, and $\text{TP}_{\text{comp}}$ is the number of calls matched to a benchmark SV. SV recall is $\text{TP}_{\text{base}}/(\text{TP}_{\text{base}} + \text{FN})$ and precision is $\text{TP}_{\text{comp}}/(\text{TP}_{\text{comp}} + \text{FP})$. The two counts can differ when one call matches several benchmark SVs.

| | | | SNP FN | | | | SNP FP | | | | SV | |
|---|---|---|---|---|---|---|---|---|---|---|---|---|
| Depth | Method | SNP TP | total | missed | nearby | genotype | total | absent | nearby | genotype | FN | FP |
| 2× | `VG + HapCUT2` | 80,589 | 175,490 | 93,650 | 7,052 | 74,788 | 98,670 | 20,725 | 3,010 | 74,935 | 817 | 217 |
| | `PanGenie + HapCUT2` | 186,697 | 69,382 | 39,782 | 4,375 | 25,225 | 42,789 | 13,496 | 3,765 | 25,528 | 671 | 758 |
| | `DipGenie` v2 | 234,307 | 21,754 | 13,011 | 2,232 | 6,511 | 20,962 | 12,175 | 2,166 | 6,621 | 464 | 151 |
| 4× | `VG + HapCUT2` | 190,476 | 65,592 | 35,420 | 4,077 | 26,095 | 54,542 | 24,520 | 3,798 | 26,224 | 565 | 299 |
| | `PanGenie + HapCUT2` | 213,789 | 42,290 | 24,221 | 3,124 | 14,945 | 26,977 | 8,587 | 3,198 | 15,192 | 635 | 728 |
| | `DipGenie` v2 | 237,871 | 18,181 | 11,493 | 1,939 | 4,749 | 17,017 | 10,310 | 1,856 | 4,851 | 431 | 142 |
| 8× | `VG + HapCUT2` | 239,054 | 17,005 | 9,961 | 2,076 | 4,968 | 33,803 | 25,804 | 2,933 | 5,066 | 464 | 292 |
| | `PanGenie + HapCUT2` | 233,943 | 22,127 | 13,608 | 2,255 | 6,264 | 14,480 | 5,271 | 2,709 | 6,500 | 576 | 723 |
| | `DipGenie` v2 | 239,240 | 16,833 | 11,001 | 1,905 | 3,927 | 15,266 | 9,408 | 1,833 | 4,025 | 452 | 140 |
| 16× | `VG + HapCUT2` | 242,917 | 13,138 | 8,534 | 1,707 | 2,897 | 16,644 | 11,695 | 1,967 | 2,982 | 449 | 218 |
| | `PanGenie + HapCUT2` | 242,086 | 13,964 | 9,362 | 1,949 | 2,653 | 10,030 | 4,586 | 2,513 | 2,931 | 525 | 700 |
| | `DipGenie` v2 | 239,549 | 16,513 | 11,089 | 1,886 | 3,538 | 13,686 | 8,335 | 1,731 | 3,620 | 450 | 137 |
| 32× | `VG + HapCUT2` | 244,548 | 11,520 | 7,758 | 1,585 | 2,177 | 12,599 | 8,473 | 1,852 | 2,274 | 433 | 226 |
| | `PanGenie + HapCUT2` | 243,567 | 12,503 | 8,559 | 1,910 | 2,034 | 9,646 | 4,711 | 2,623 | 2,312 | 534 | 733 |
| | `DipGenie` v2 | 239,541 | 16,526 | 11,286 | 1,900 | 3,340 | 12,965 | 7,919 | 1,598 | 3,448 | 468 | 139 |
| Total | `VG + HapCUT2` | 245,414 | 10,649 | 7,185 | 1,562 | 1,902 | 11,366 | 7,523 | 1,841 | 2,002 | 440 | 201 |
| | `PanGenie + HapCUT2` | 244,219 | 11,841 | 8,537 | 1,874 | 1,430 | 8,791 | 4,557 | 2,499 | 1,735 | 533 | 753 |
| | `DipGenie` v2 | 239,968 | 16,100 | 11,045 | 1,825 | 3,230 | 12,661 | 7,674 | 1,668 | 3,319 | 461 | 122 |

**Table A10:** SNP and SV errors on HG002 chromosome 1 with short reads only. TP, FN and FP denote true positives, false negatives and false positives. We use the error categories and counting conventions of Table A9.

| | | | SNP FN | | | | SNP FP | | | | SV | |
|---|---|---|---|---|---|---|---|---|---|---|---|---|
| Depth | Method | SNP TP | total | missed | nearby | genotype | total | absent | nearby | genotype | FN | FP |
| 2× | `VG + HapCUT2` | 80,589 | 175,490 | 93,650 | 7,052 | 74,788 | 98,670 | 20,725 | 3,010 | 74,935 | 817 | 217 |
| | `PanGenie + HapCUT2` | 186,697 | 69,382 | 39,782 | 4,375 | 25,225 | 42,789 | 13,496 | 3,765 | 25,528 | 668 | 754 |
| | `DipGenie` v2 | 234,501 | 21,560 | 13,110 | 2,161 | 6,289 | 20,650 | 12,129 | 2,124 | 6,397 | 457 | 149 |
| 4× | `VG + HapCUT2` | 190,476 | 65,592 | 35,420 | 4,077 | 26,095 | 54,542 | 24,520 | 3,798 | 26,224 | 564 | 299 |
| | `PanGenie + HapCUT2` | 213,789 | 42,290 | 24,221 | 3,124 | 14,945 | 26,977 | 8,587 | 3,198 | 15,192 | 634 | 727 |
| | `DipGenie` v2 | 237,980 | 18,081 | 11,315 | 1,965 | 4,801 | 17,220 | 10,511 | 1,825 | 4,884 | 430 | 146 |
| 8× | `VG + HapCUT2` | 239,054 | 17,005 | 9,961 | 2,076 | 4,968 | 33,803 | 25,804 | 2,933 | 5,066 | 464 | 291 |
| | `PanGenie + HapCUT2` | 233,943 | 22,127 | 13,608 | 2,255 | 6,264 | 14,480 | 5,271 | 2,709 | 6,500 | 573 | 720 |
| | `DipGenie` v2 | 239,308 | 16,760 | 10,848 | 1,932 | 3,980 | 15,755 | 9,789 | 1,890 | 4,076 | 449 | 137 |
| 16× | `VG + HapCUT2` | 242,917 | 13,138 | 8,534 | 1,707 | 2,897 | 16,644 | 11,695 | 1,967 | 2,982 | 445 | 215 |
| | `PanGenie + HapCUT2` | 242,086 | 13,964 | 9,362 | 1,949 | 2,653 | 10,030 | 4,586 | 2,513 | 2,931 | 537 | 709 |
| | `DipGenie` v2 | 239,594 | 16,467 | 10,954 | 1,889 | 3,624 | 13,830 | 8,361 | 1,748 | 3,721 | 453 | 120 |
| 32× | `VG + HapCUT2` | 244,548 | 11,520 | 7,758 | 1,585 | 2,177 | 12,599 | 8,473 | 1,852 | 2,274 | 428 | 220 |
| | `PanGenie + HapCUT2` | 243,567 | 12,503 | 8,559 | 1,910 | 2,034 | 9,646 | 4,711 | 2,623 | 2,312 | 527 | 729 |
| | `DipGenie` v2 | 239,668 | 16,405 | 11,097 | 1,920 | 3,388 | 13,142 | 7,988 | 1,665 | 3,489 | 464 | 136 |
| Total | `VG + HapCUT2` | 245,414 | 10,649 | 7,185 | 1,562 | 1,902 | 11,366 | 7,523 | 1,841 | 2,002 | 437 | 203 |
| | `PanGenie + HapCUT2` | 244,219 | 11,841 | 8,537 | 1,874 | 1,430 | 8,791 | 4,557 | 2,499 | 1,735 | 521 | 737 |
| | `DipGenie` v2 | 240,064 | 16,004 | 10,971 | 1,853 | 3,180 | 12,737 | 7,799 | 1,667 | 3,271 | 456 | 119 |

**Table A11:** Switch and Hamming error rates (%) of the returned HG002 chromosome 1 haplotypes (actual) and after truth-guided rephasing with fixed genotypes (rephased). Truth-guided rephasing provides a phase oracle for the correctly genotyped calls. After splitting multi-allelic records, we assign the truth phase to every heterozygous call matching a truth heterozygote in position and both alleles. We flip each remaining heterozygous call exactly when the preceding matched call was flipped. We retain all genotypes and mask and score the rephased haplotypes in the same way as the actual ones. Rephasing corrects both the orientation of phase blocks and switches between matched calls. Unmatched calls retain only their phase relative to the preceding matched call. The rephased rate is therefore a diagnostic, not a lower bound or an exact decomposition of the error. The `VG + HapCUT2` pipeline at 2× has no heterozygous call, so its rephased rates equal its actual rates.

| | | Short reads + Hi-C | | | | Short reads | | | |
|---|---|---|---|---|---|---|---|---|---|
| | | Switch | | Hamming | | Switch | | Hamming | |
| Depth | Method | Actual | Rephased | Actual | Rephased | Actual | Rephased | Actual | Rephased |
| 2× | `VG + HapCUT2` | 16.69 | 16.69 | 49.93 | 49.93 | 16.69 | 16.69 | 49.93 | 49.93 |
| | `PanGenie + HapCUT2` | 24.47 | 15.89 | 49.79 | 20.82 | 23.95 | 15.77 | 49.79 | 20.63 |
| | `DipGenie` v2 | 6.49 | 5.91 | 48.47 | 4.67 | 6.14 | 5.84 | 48.18 | 4.77 |
| 4× | `VG + HapCUT2` | 22.36 | 12.87 | 49.77 | 18.47 | 22.32 | 12.90 | 49.79 | 18.42 |
| | `PanGenie + HapCUT2` | 24.18 | 13.97 | 49.47 | 13.89 | 23.81 | 13.89 | 49.66 | 13.75 |
| | `DipGenie` v2 | 6.29 | 5.27 | 42.76 | 4.02 | 5.56 | 5.25 | 49.60 | 3.98 |
| 8× | `VG + HapCUT2` | 19.66 | 5.80 | 45.33 | 4.16 | 20.05 | 5.79 | 49.60 | 4.60 |
| | `PanGenie + HapCUT2` | 20.70 | 10.30 | 37.51 | 8.42 | 20.90 | 10.29 | 49.70 | 8.27 |
| | `DipGenie` v2 | 6.37 | 5.11 | 11.21 | 3.80 | 5.51 | 5.07 | 48.22 | 3.76 |
| 16× | `VG + HapCUT2` | 13.00 | 4.77 | 14.75 | 3.42 | 17.81 | 4.83 | 49.79 | 3.46 |
| | `PanGenie + HapCUT2` | 14.05 | 7.25 | 17.46 | 5.69 | 18.37 | 7.68 | 49.92 | 5.95 |
| | `DipGenie` v2 | 6.25 | 5.02 | 7.49 | 3.81 | 5.39 | 4.98 | 49.58 | 3.79 |
| 32× | `VG + HapCUT2` | 7.98 | 4.15 | 6.63 | 2.88 | 16.44 | 4.19 | 49.56 | 2.91 |
| | `PanGenie + HapCUT2` | 8.62 | 5.89 | 7.82 | 4.88 | 16.75 | 6.88 | 49.69 | 5.36 |
| | `DipGenie` v2 | 6.05 | 5.01 | 5.70 | 3.88 | 5.39 | 4.97 | 47.20 | 3.83 |
| Total | `VG + HapCUT2` | 5.60 | 3.72 | 4.59 | 2.97 | 15.42 | 3.80 | 49.64 | 2.70 |
| | `PanGenie + HapCUT2` | 6.57 | 5.39 | 5.53 | 4.52 | 15.92 | 6.61 | 49.62 | 5.23 |
| | `DipGenie` v2 | 5.63 | 4.91 | 4.73 | 3.78 | 5.36 | 4.94 | 48.35 | 3.76 |

**Table A12:** Linkage evidence and recombination counts across sequencing depths on HG002 chromosome 1 (Sections 3.4 and 3.7). In the Hi-C pairs column, we count retained pairs with markers on both ends (Appendix D.3). The Hi-C weight at $\geq 10$ kb is the sum of $\omega_g^{\mathrm{pre}}$ over factors with two heterozygous targets in $P^{\mathrm{rd}}$, the stage-1 pair reoriented using read factors alone. We include only pairs whose ends map at least 10 kb apart on chromosome 1 of CHM13 v2.0 [46]. We express weights before confidence scaling in observation units (Appendix D.1); each observation contributes at most $1/9$ because $t_s \leq 1/3$. The Hi-C weight over all separations is the same sum without the 10 kb restriction; the weight at $\geq 10$ kb is 23.5–28.5% of it. In the Recombinations used columns, we report the number of recombinations counted toward $R = 2140$, excluding suffix exchanges.

| | Short reads + Hi-C | | | | Short reads |
|---|---:|---:|---:|---:|---:|
| | | Hi-C weight | | Recombinations | Recombinations |
| Depth | Hi-C pairs | at $\geq 10$ kb | all | used | used |
| 2× | 390,539 | 55.4 | 236.2 | 2,140 | 2,140 |
| 4× | 802,483 | 262.2 | 948.3 | 2,139 | 2,140 |
| 8× | 1,610,095 | 769.1 | 2,695.3 | 2,139 | 2,140 |
| 16× | 3,212,888 | 1,680.9 | 5,895.8 | 2,139 | 2,140 |
| 32× | 6,458,480 | 3,675.8 | 13,064.9 | 2,137 | 2,140 |
| Total | 11,401,984 | 6,986.8 | 24,991.6 | 2,138 | 2,140 |
